# GABPA and DDX41 link angiogenic function to RNA-DNA triplex interactions

**DOI:** 10.64898/2026.12.15.774209

**Authors:** Praveenya Tirunagari, Agnes Y. Krüger, Timothy Warwick, Marie E. Bayer, Simonida Zehr, Stefan Günther, James A. Oo, Rajkumar Savai, Stefan Knapp, Ingo Ebersberger, Alfredo Cabrera-Orefice, Ilka Wittig, Ralf P. Brandes, Matthias S. Leisegang

## Abstract

Blood vessel growth requires tight coordination of transcription, DNA replication and chromatin assembly. How ETS transcription factors integrate these processes, and whether RNA-chromatin interactions contribute, remains poorly understood. Here, we identify the ETS transcription factor GA-binding protein subunit alpha (GABPA) as a ubiquitously expressed endothelial protein required for proliferation, wound closure and angiogenic sprouting in human umbilical vein endothelial cells. GABPA depletion reduced the S-phase fraction and repressed E2F-associated, cell-cycle and replication-dependent histone genes. Nuclear proteomics, native complexome profiling and proximity ligation assays placed the DEAD-box helicase DDX41 in close association with the GABPA-GABPB1 complex. DDX41 depletion recapitulated key angiogenic defects, affected overlapping transcriptional programs and diminished GABPA proximity to RNA-DNA hybrids. By integrating nuclease-treated RNA immunoprecipitation, RNA-DNA contact maps and triplex prediction, we identified candidate RNA-DNA triplex pairs linked to GABPA-sensitive genes. Two of these, LAMC1-PIK3CG and HNRNPU-PRIM1, were subjected to functional analysis. Depleting the RNA source genes LAMC1 or HNRNPU lowered expression of the respective target gene and impaired sprouting and network formation. Together, our findings connect GABPA and DDX41 to endothelial angiogenic competence and reveal a candidate RNA-chromatin regulatory layer, in which transcripts of protein-coding genes may contribute to endothelial gene control.

## Introduction

The vascular endothelium forms a dynamic interface between blood and tissue. It maintains barrier function, controls vascular tone and inflammation, and initiates angiogenic growth when local oxygen or nutrient demand requires the formation of new vessels^1–3^. These functions depend on coordinated transcriptional programs that adapt endothelial identity and behavior to tissue-specific and environmental cues^3^. Angiogenesis requires tight coordination of endothelial proliferation with sprouting behavior^4^. During S phase, DNA replication is coupled to the synthesis of replication-dependent histones required to package newly synthesized DNA^5,6^. Disruption of this coordination may therefore limit endothelial proliferative competence and angiogenic growth.

ETS transcription factors are prominent DNA-binding regulators of endothelial biology. Members including ETV2, ERG, FLI1 and ETS1 control endothelial specification, identity and angiogenic gene expression^7,8^. However, the ETS family contains additional members, though their role in maintaining endothelial homeostasis is not well understood. GA Binding Protein Transcription Factor Subunit Alpha (GABPA) is an unusual member of this family as it acts as the DNA-binding alpha subunit of a heteromeric GA-binding protein (GABP) complex together with a co-factor, the non-DNA-binding GABPB subunits^9,10^. This modular architecture separates sequence-specific DNA recognition from GABPB-mediated transcriptional activation and may enable GABPA to integrate canonical ETS-dependent transcription with additional nuclear regulatory mechanisms^10^. Moreover, GABPA is the only ETS transcription factor containing an On-SighT (OST)-domain, which could serve as a binding platform to the co-activator histone acetyltransferase CBP/p300^11^. During development, GABPA is required for early embryogenesis^12^, cell-cycle progression^13^, zygotic gene activation and pluripotency establishment in epiblasts^14^, and is a predicted transcriptional regulator of vasculature development^15^. Although GABPA has been implicated in endothelial *ROBO4* promoter regulation^16^, its global contribution to primary endothelial homeostasis and angiogenic function remains poorly defined.

RNA-containing chromatin structures provide an additional layer of gene regulation. RNA-DNA interactions can occur as R-loops, in which an RNA strand hybridizes with one DNA strand and displaces the other^17^, or as RNA-DNA triplexes, in which RNA binds within the major groove of double-stranded DNA by Hoogsteen or reverse Hoogsteen base pairing^18^. These structures differ in RNase H sensitivity, protein composition and regulatory potential, but both can influence transcription, replication, genome stability and chromatin organization^18^. In endothelial cells, RNA-DNA interactions have emerged as functionally relevant components of gene control^19–22^. Nevertheless, the proteins that assemble and regulate such structures within angiogenic and replication-associated gene programs are still poorly defined.

DDX41 is a predominantly nuclear DEAD-box helicase with established roles in RNA processing and innate immune nucleic-acid sensing^23,24^. In the nucleus, DDX41 coordinates pre-mRNA splicing with transcriptional elongation and limits R-loop accumulation and DNA replication stress^24^. These functions suggest that DDX41 connects RNA-containing chromatin structures with transcriptional protein complexes.

Here, we identify GABPA as a ubiquitously expressed endothelial ETS factor required for proliferation, scratch-wound closure and angiogenic sprouting. Functional assays and transcriptome profiling link GABPA depletion to reduced expression of cell cycle- and histone-associated genes. Nuclear proteomics, complexome profiling and interaction assays identify DDX41 as a GABPA-associated protein with overlapping functional and transcriptional effects. By integrating nuclease-treated RNA immunoprecipitation, RNA-DNA interaction maps and triplex prediction, we further identify candidate triplex forming RNAs (TFR) and their DNA triplex target sites (TTS). Analyses of the TFR-TTS pairs *LAMC1*-*PIK3CG* and *HNRNPU*-*PRIM1* connect these candidates to target-gene expression and endothelial angiogenic function.

## Results

### GABPA is ubiquitously expressed and required for angiogenic endothelial function

To identify ETS transcription factors with relevance for endothelial cells, ETS family member expression was first compared across 1,112 FANTOM5 samples and across different primary human endothelial cell types^25^. This analysis revealed a restricted set of ETS factors with consistent endothelial expression and identified GABPA as a ubiquitously expressed member of this family (**Fig. 1a, b**). Re-analysis of endothelial perturbation datasets^26–39^ indicated that GABPA expression remained relatively stable across diverse conditions, including inflammatory cytokines, hypoxia, shear stress, growth factor stimulation and cellular stress (**Fig. 1c**). Thus, GABPA is ubiquitously expressed in endothelial cells and its RNA abundance remains relatively stable across the perturbations examined.

**Figure 1.**
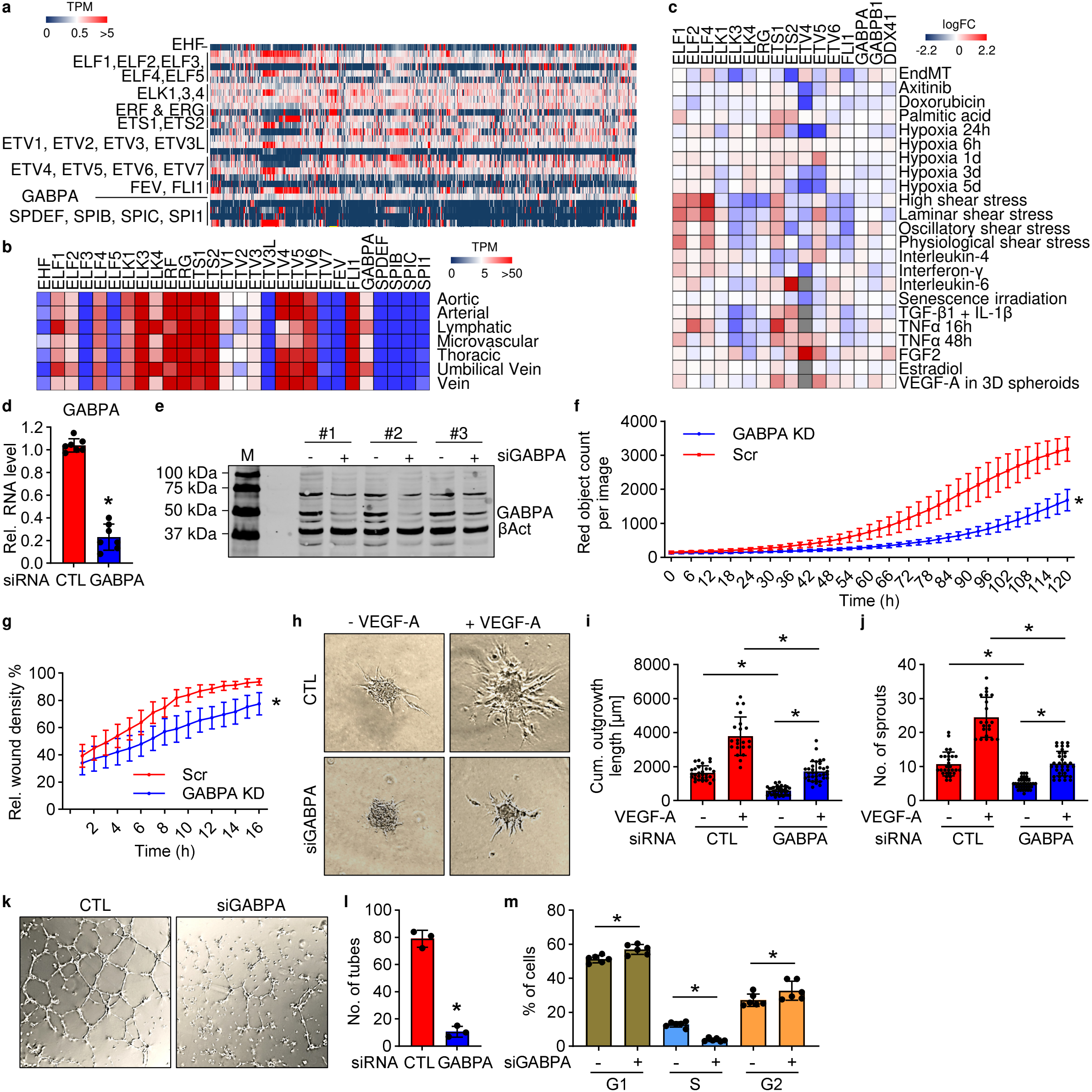
GABPA is ubiquitously expressed and required for endothelial angiogenic function. **(a)** ETS transcription factor family member expression across 1,112 FANTOM5 samples. Each line represents one ETS transcription factor. **(b)** Heat map displaying expression of ETS transcription factor family members in different human endothelial cell types. TPM, transcripts per million. **(c)** Heat map of log2 fold changes (LogFC) of selected ETS transcription familly members, GABPB1 and DDX41 in the indicated HUVEC perturbation datasets. **(d)** RT-qPCR after siRNA-mediated knockdown of GABPA in HUVEC. CTL, scrambled siRNA. n=7, unpaired t-test. **(e)** Western analysis after siRNA-mediated knockdown of GABPA in three independent HUVEC batches. Beta-actin served as loading control. -, scrambled siRNA. **(f)** Proliferation assay of HUVEC after siRNA-mediated knockdown of GABPA. n=12, Two-Way ANOVA. **(g)** Scratch-wound closure assay of HUVEC after siRNA-mediated knockdown of GABPA. n=12, Two-Way ANOVA. **(h-j)** Spheroid outgrowth assay of HUVEC after siRNA-mediated knockdown of GABPA in the presence or absence of VEGF-A. Representative images are shown in h, cumulative outgrowth length in i and number of sprouts in j. CTL, scrambled siRNA. n=21-35, One-way ANOVA with Bonferroni post-hoc test. **(k, l)** Matrigel network formation assay of HUVEC after siRNA-mediated knockdown of GABPA. Representative images are shown in k and number of tubes in l. CTL, scrambled siRNA. n=3, unpaired t-test. **(m)** Cell cycle analysis of HUVEC after siRNA-mediated knockdown of GABPA. Cell-cycle distribution was determined by BrdU incorporation and propidium iodide staining. -, scrambled siRNA. n=6, One-Way ANOVA with Tukey post hoc test. Error bars are defined as mean +/- SD. *p<0.05.

The functional relevance of GABPA was assessed by siRNA-mediated depletion in human umbilical vein endothelial cells (HUVEC). Knockdown efficiency was confirmed by RT-qPCR and western analysis in independent HUVEC batches (**Fig. 1d, e**). Loss of GABPA reduced endothelial proliferation and impaired scratch-wound closure (**Fig. 1f, g**). Moreover, GABPA depletion reduced both basal and VEGF-A-induced spheroid outgrowth (**Fig. 1h-j**) and network formation in Matrigel assays (**Fig. 1k, l**). Consistent with these functional defects, cell-cycle analysis showed an altered distribution of endothelial cells after GABPA depletion: the fractions of cells in G0/G1 and G2/M were increased, whereas the S-phase fraction was reduced (**Fig. 1m**). Together, these data establish that GABPA is required for endothelial proliferative and angiogenic function.

### GABPA loss suppresses E2F/S-phase and replication-dependent histone programs

To define the transcriptional programs controlled by GABPA, RNA-seq was performed after GABPA knockdown in HUVEC (**Supplementary Table 1**). GABPA depletion induced a broad transcriptional response that comprised both up- and downregulated genes (**Fig. 2a, b, Supplementary Fig. 1b-d**) without affecting selected endothelial-specific marker gene expression (**Supplementary Fig. 1e-f**). In line with our functional findings, gene ontology and PANTHER enrichment^40,41^ analyses showed that downregulated genes were significantly enriched for cell-cycle, DNA replication, DNA metabolism, chromatin and chromatin-regulatory categories (**Fig. 2c-e**). Inspection of the downregulated transcripts revealed a coordinated repression of E2F- and S-phase-associated genes (**Fig. 2f**) as well as a reduction in genes involved in DNA metabolism and chromatin regulation (**Fig. 2g, h**). This group also included histone chaperones and chromatin-associated factors together with a pronounced set of replication-dependent histone genes, including H1, H2A, H2B, H3 and H4 family members (**Fig. 2g, i**). The simultaneous reduction of cell-cycle regulators and histones suggests that GABPA supports a cellular S-phase state in which DNA replication and histone gene expression remain coordinated, which is in line with our cell cycle analysis.

**Figure 2.**
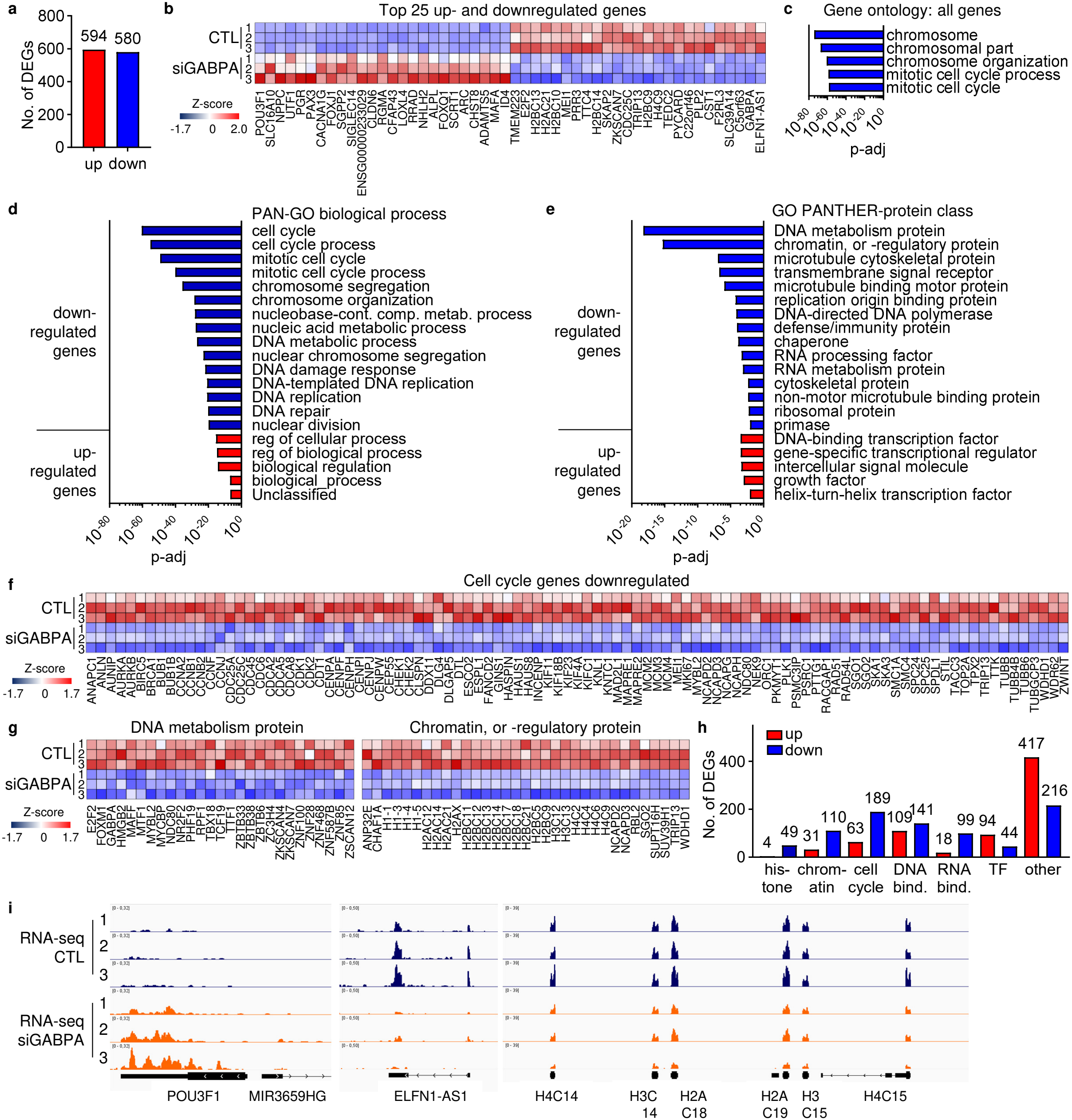
Loss of GABPA suppresses cell-cycle- and chromatin-/histone-associated gene expression. **(a)** RNA-seq of HUVECs after siRNA-mediated knockdown of GABPA. Differentially expressed genes (DEGs) were separated into up- and downregulated genes. n=3. Numbers of up- and downregulated genes are shown. The displayed counts correspond to p-adj ≤ 0.05. **(b)** Heat map displaying the top 25 up- and downregulated genes after GABPA knockdown. CTL, scrambled siRNA. **(c)** Gene ontology analysis of all DEGs ranked by adjusted p-value. **(d, e)** PANTHER GO (PAN-GO) biological process (d) and PANTHER protein class enrichment analysis (e) of separated up- and downregulated genes. **(f, g)** Heat maps of downregulated cell-cycle genes (f) and genes assigned to DNA metabolism, chromatin and chromatin-regulatory genes (g). CTL, scrambled siRNA. **(h)** Counts of DEGs assigned to the indicated protein classes. Please note that some proteins are assigned to multiple protein classes or GO terms. **(i)** Integrative Genome browser (IGV) tracks of the siGABPA RNA-seq data at selected gene loci (left: chr1:38,043,551-38,048,749 (hg38), middle: chr7:1,736,358-1,743,637 (hg38), right: chr1:149,828,875-149,865,863 (hg38). CTL, scrambled siRNA.

### GABPA forms a nuclear complex with GABPB1 and DDX41

To identify nuclear proteins associated with GABPA, endogenous GABPA was immunoprecipitated from nuclear extracts of control and GABPA-depleted HUVEC and analyzed by mass spectrometry (**Supplementary Table 2**). The canonical GABPA co-factor GABPB1 was enriched, as expected for the GABP complex^9^. Notably, this analysis identified the RNA helicase DDX41 as a previously unrecognized GABPA-associated protein (**Fig. 3a**). The association of GABPA with DDX41 was further supported by western analysis following endogenous DDX41 immunoprecipitation (**Fig. 3b**). Immunofluorescence analysis demonstrated nuclear localization of both GABPA and DDX41 (**Fig. 3c, Supplementary Fig. 1g**). The nuclear proximity of these proteins was then assessed *in situ*. Proximity ligation assays detected signals between GABPA and DDX41 as well as between GABPB1 and DDX41 in endothelial nuclei, whereas control reactions lacking one primary antibody produced no signal (**Fig. 3d, Supplementary Fig. 1h**). These results demonstrate close nuclear proximity between DDX41 and the GABPA-GABPB1 transcription factor complex. A complexome profiling approach^42^ provided an independent assessment of the GABPA-associated nuclear assemblies. High-resolution clear-native (hrCN) electrophoresis followed by mass spectrometry revealed overlapping abundance profiles of GABPA, GABPB1 and DDX41 in the approximately 115-175 kDa range (**Fig. 3e, Supplementary Table 3**). Co-migration persisted after DNase I treatment before separation, arguing against an association mediated exclusively by DNA bridging (**Fig. 3f**).

**Figure 3.**
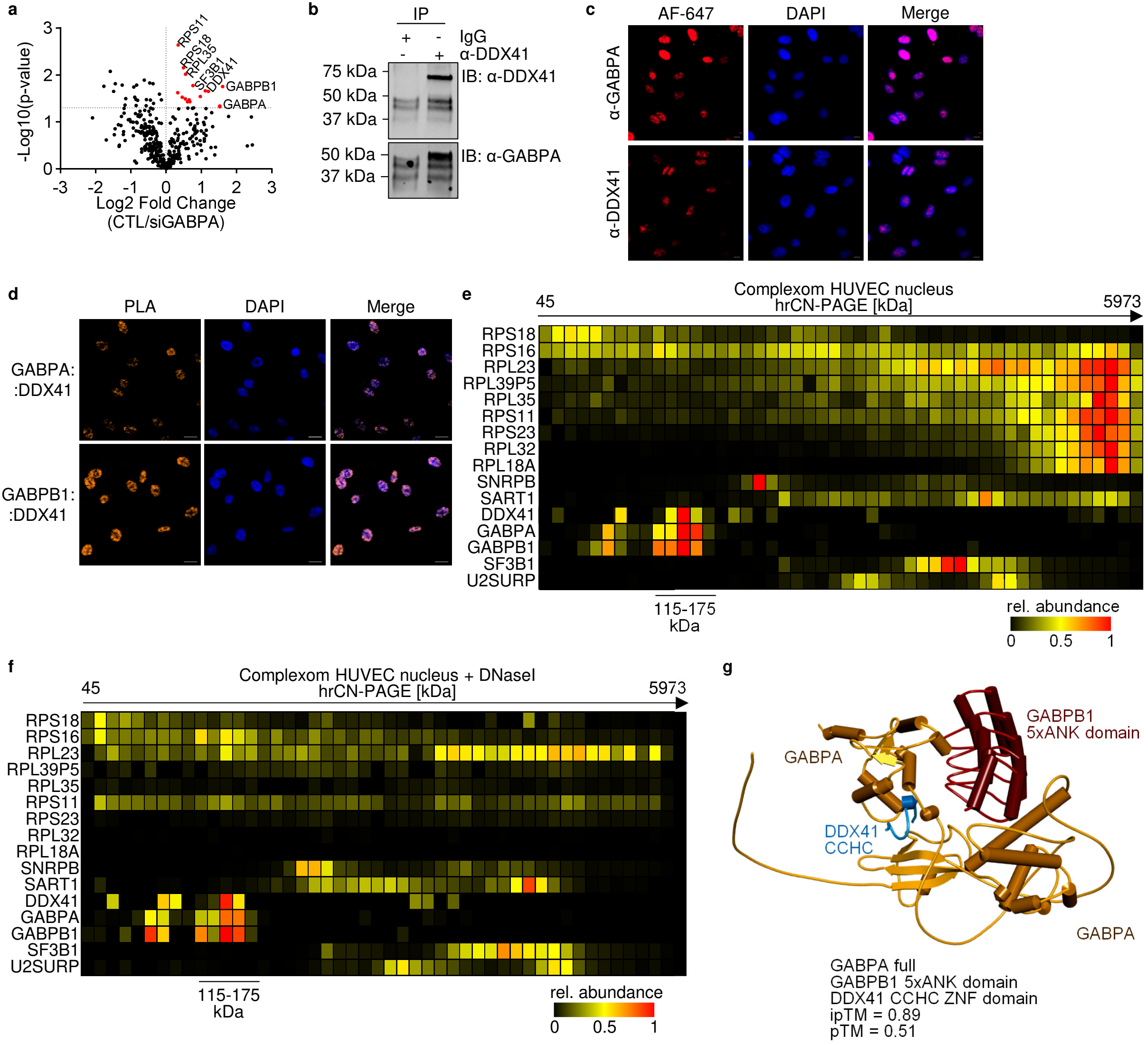
GABPA forms a nuclear complex with its co-factor GABPB1 and the RNA helicase DDX41. **(a)** Volcano plot of proteins recovered by anti-GABPA immunoprecipitation from control or GABPA-depleted HUVEC nuclear extracts, followed by mass spectrometry. CTL, scrambled siRNA. n=4 for both groups. The y axis shows −log₁₀ of the nominal P value from a two-sided unpaired Student’s t-test. Red dots indicate proteins identified as potential interaction partners due to their presence in Scr versus siGABPA anti-GABPA IP. **(b)** Western analysis after IP with anti-DDX41 antibodies or control IgG from HUVEC nuclear extracts. Antibodies against DDX41 and GABPA were used for immunoblotting (IB). **(c)** Immunofluorescence for GABPA or DDX41, with Alexa Fluor 647 signal shown in red and DAPI-stained nuclei in blue. Scale bar indicates 10 µm. **(d)** Proximity ligation assay (PLA) between DDX41 and GABPA or GABPB1. Orange dots indicate proximity-based interaction and DAPI stains nuclei. Scale bar indicates 10 µm. **(e, f)** Complexome analysis of GABPA-interacting proteins by hrCN-PAGE followed by mass spectrometry in HUVEC nuclei without treatment (e) or after DNase I digestion (f). **(g)** AlphaFold3 model containing full-length GABPA, the GABPB1 ankyrin-repeat region and the DDX41 CCHC-type zinc-finger region; ipTM = 0.89 and pTM = 0.51. ipTM, interface predicted TM-score; pTM, predicted TM-score.

AlphaFold3 (AF3) modelling^43^ was performed to investigate potential interaction interfaces between GABPA, GABPB1 and DDX41. Modelling of the GABPA ETS region and the GABPB1 ankyrin repeat domain was consistent with the previously described GABPA-GABPB1 core interface^9^. Domain-resolved modelling further suggested that the GABPA On-SighT (OST) domain may provide an additional interaction surface for GABPB1 ankyrin repeats and for the C-terminal CCHC Zinc Finger type-containing region of DDX41 (**Supplementary Fig. 3a-c**). Furthermore, AF3 predicted a confident interface predicted TM-score (ipTM) of 0.89 for full-length GABPA with the ankyrin repeats of GABPB1 and the C-terminal CCHC Zinc Finger type-containing region of DDX41 (**Fig. 3g**). These data support the presence of a defined GABPA-GABPB1 core complex and suggest that DDX41 association may occur through a more flexible, domain-restricted or context-dependent interface.

Phylogenetic profiling revealed that the components of the GABPA-GABPB1-DDX41 complex can be traced back to the last common ancestor of *Bilateria*, with GABPA and GABPB1 subsequently lost in nematodes (**Supplementary Fig. 4a, b**). Orthologs of all three proteins are also present in Cnidaria, however, cnidarian GABPA lacks the SAM-PNT domain (**Supplementary Fig. 4c**). Thus, the complex in the form described here is specific to Bilateria.

### Loss of DDX41 and GABPA expression have similar effects on endothelial angiogenic function

To determine whether the GABPA-associated helicase contributes to endothelial function, DDX41 was depleted by siRNA. RT-qPCR and western blot confirmed efficient knockdown (**Fig. 4a, b**). Loss of DDX41 markedly impaired endothelial cell proliferation (**Fig. 4c**), reduced cumulative spheroid sprout length and sprout number under basal conditions and after VEGF-A stimulation (**Fig. 4d-f**), and impaired network formation on Matrigel (**Fig. 4g, h**). Thus, DDX41 depletion recapitulated several of the functional defects observed after GABPA loss.

**Figure 4.**
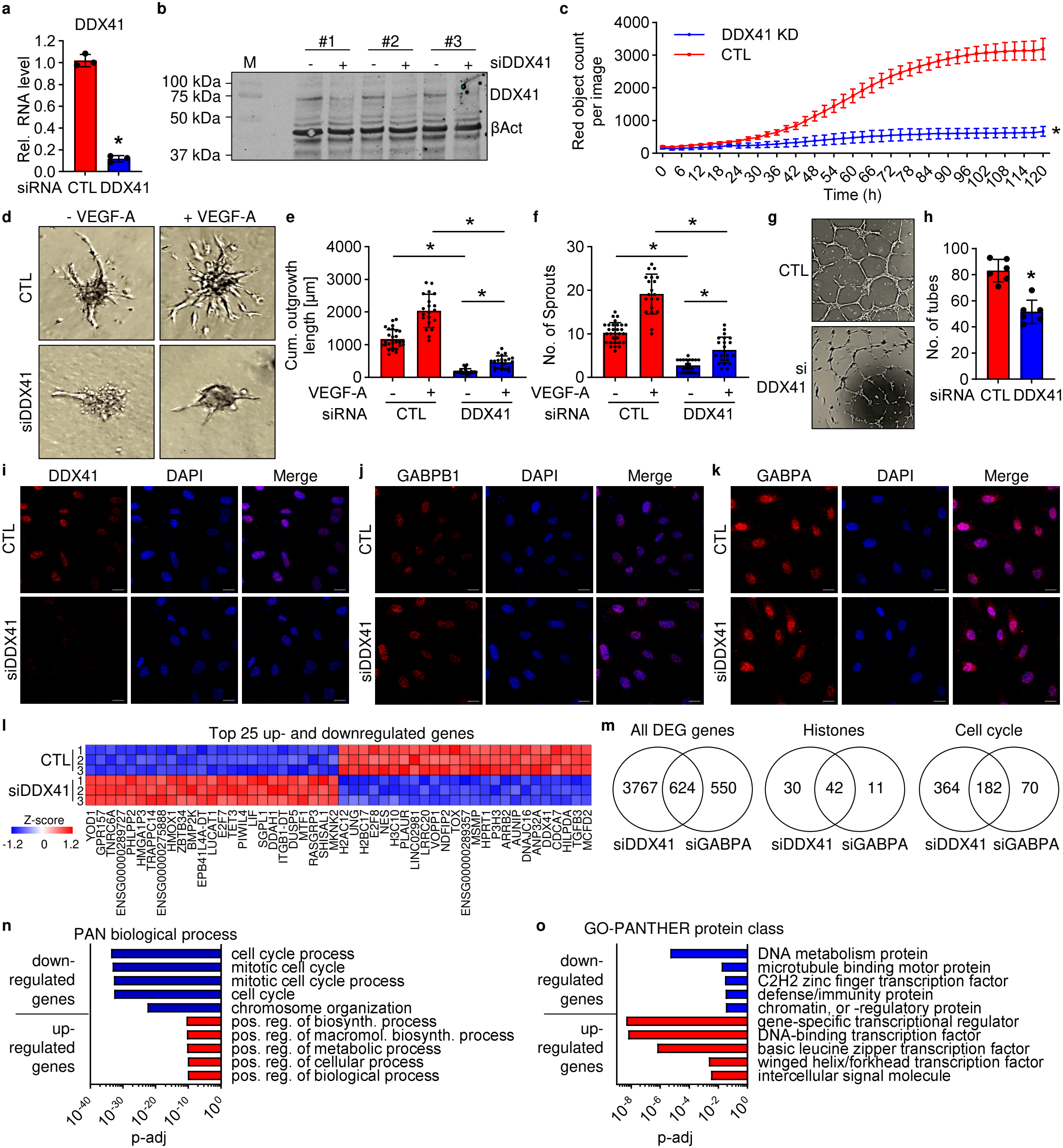
DDX41 depletion impairs endothelial angiogenic function and affects GABPA-sensitive transcriptional programs. **(a)** RT-qPCR after siRNA-mediated knockdown of DDX41 in HUVEC. n=3, unpaired t-test. **(b)** Western blot analysis following siRNA-mediated knockdown of DDX41 in three independent HUVEC batches. β-actin served as the loading control. **(c)** Proliferation assay of HUVECs depleted of DDX41 via siRNA. n=12, Two-way ANOVA. **(d-f)** Spheroid outgrowth assay with or without siRNA-mediated knockdown of DDX41 in HUVEC. Representative images are displayed in (d), cumulative outgrowth length in (e), and sprout number in (f). n=20-28, One-way ANOVA with Bonferroni post hoc test. **(g, h)** Matrigel network formation assay of HUVECs after siRNA-mediated knockdown of DDX41. Representative images are shown in (g) and number of tubes in (h). n=6, unpaired t-test. **(i-k)** Immunofluorescence of HUVEC with anti-DDX41, anti-GABPB1 or anti-GABPA with or without siRNA-mediated knockdown of DDX41. Alexa Fluor 647 signal is shown in red and DAPI in blue. Scale bar indicates 10 µm. **(l)** Heatmap of the top 25 up- and downregulated genes after DDX41 knockdown. Genes were selected with |log₂FC| > 0.3. **(m)** Overlap of differentially expressed genes after DDX41 or GABPA knockdown, shown for all genes, the histone-related set and the cell-cycle-associated set; overlap criteria were |log₂FC| > 0.3 and adjusted P ≤ 0.05. **(n, o)** PANTHER biological process (n) and protein class (o) enrichment analyses of up- and downregulated genes after DDX41 knockdown. CTL, scrambled siRNA. Error bars are defined as mean +/- SD. *p<0.05.

Immunofluorescence confirmed depletion of nuclear DDX41, while GABPA and GABPB1 retained their nuclear localization without a marked reduction in signal (**Fig. 4i-k, Supplementary Fig. 5a**). RNA-seq revealed a broad transcriptional response to DDX41 depletion (**Fig. 4l, Supplementary Table 4**). Comparison with the GABPA-knockdown dataset identified overlapping differentially expressed gene sets (same direction), including histone-related and cell-cycle-associated genes (**Fig. 4m**, **Supplementary Fig. 5b, c**). The genes that were reduced after DDX41 depletion were enriched in modulators of cell cycle and chromosome organization processes, as well as in transcripts coding for DNA metabolism and chromatin-associated proteins (**Fig. 4n, o**). Pathway analysis additionally identified angiogenesis and several growth-factor-associated signaling pathways among the affected gene sets (**Supplementary Fig. 5d**). DDX41 therefore supports endothelial angiogenic competence and gene-expression programs that overlap with those sensitive to GABPA depletion.

### Integrated RNA-chromatin profiling identified candidate TFR-TTS triplex pairs associated with GABPA

The identification of DDX41 in proximity to GABPA was of particular interest, as DDX41 is a predominantly nuclear DEAD-box helicase reported to limit R-loop accumulation and DNA replication stress^24^. Additionally, DDX41 was recently found in a screen for proteins potentially interacting with RNA-DNA triplexes^44^. Accordingly, the association of GABPA with RNA-DNA hybrid-containing nuclear structures was examined. GABPA depletion reduced nuclear staining with the RNA-DNA hybrid antibody S9.6^45^ (**Fig. 5a, b**). DDX41 depletion reduced nuclear PLA signal between GABPA and S9.6, whereas GABPA-dsDNA proximity was not detectably reduced (**Fig. 5c-f**). These observations indicate a selective effect on GABPA proximity to S9.6-reactive structures and prompted a sequence-based analysis of GABPA-associated RNA-DNA contacts.

**Figure 5.**
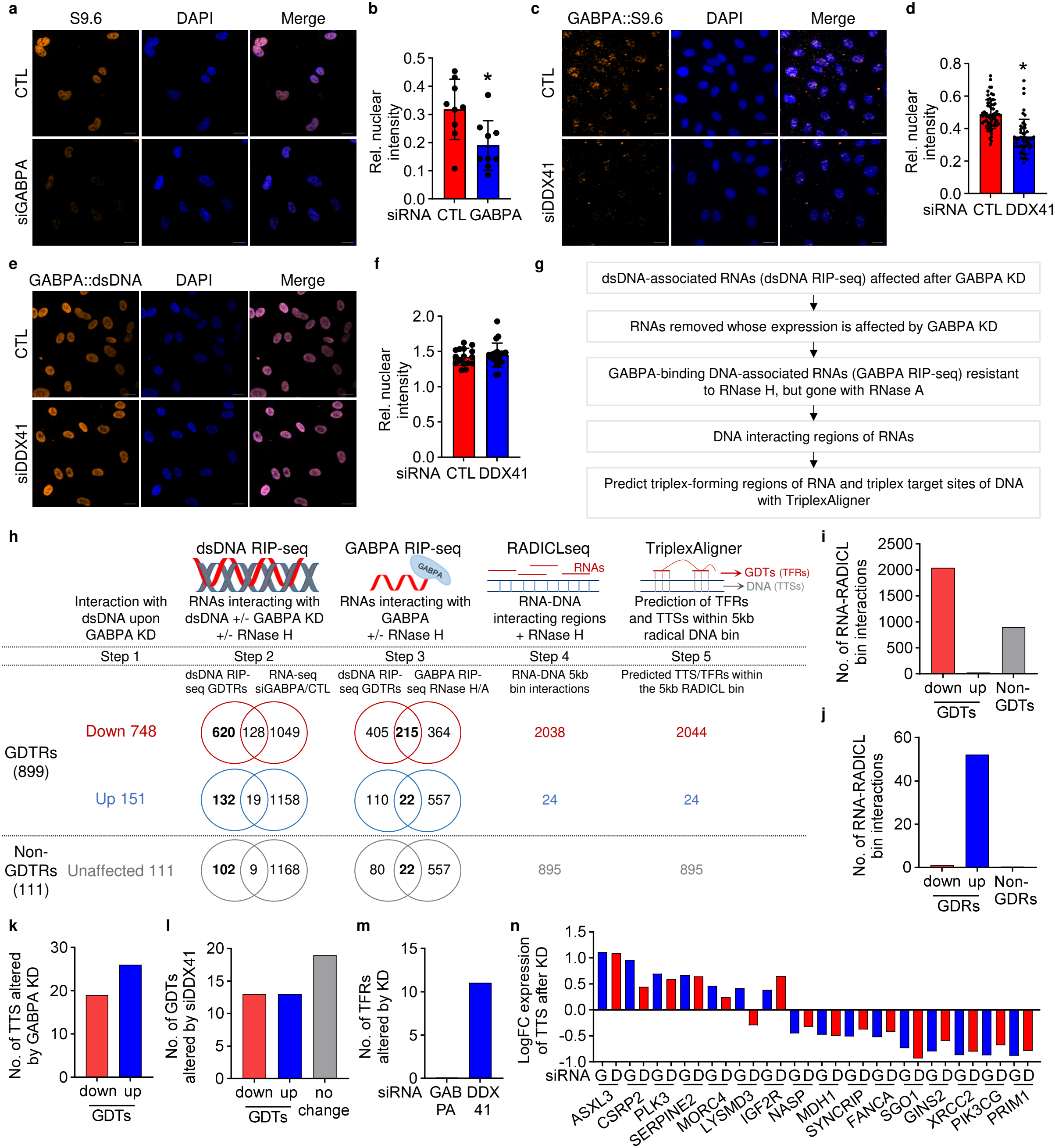
Integrated RNA-chromatin profiling identifies GABPA-associated candidate TFR-TTS pairs. **(a, b)** S9.6 immunofluorescence after GABPA knockdown (a) and quantification of nuclear S9.6 signal normalized to DAPI intensity (b). Scale bar indicates 10 µm. **(c-f)** Proximity ligation assays between GABPA and S9.6 (c, d) or dsDNA (e, f) in control and DDX41-depleted HUVECs. Representative images are shown in c and e and quantification of the respective DAPI-normalized nuclear PLA signal is shown in d and f. Orange signal indicates proximity-dependent PLA amplification. Nuclei are stained with DAPI. Scale bar indicate 10 µm. **(g)** Schematic of the multi-omics pipeline used to identify GABPA-associated triplex forming regions on RNAs (TFR) and triplex DNA target genes (TTS). **(h)** Integrative analysis of dsDNA RIP-seq (±GABPA KD, ±RNase H), GABPA RIP-seq (±RNase H/RNase A), RADICL-seq (+RNase H), and TriplexAligner predictions to identify GABPA-interacting triplex regions. In step 1, RNase H-resistant chromatin-associated RNAs with decreased, increased, or unchanged interactions upon GABPA KD were classified as Down-GDTRs, Up-GDTRs, or Non-GDTRs (GABPA-dependent triplex-forming RNAs), respectively. In step 2, to exclude abundance-driven effects, differentially expressed genes (DEGs) following GABPA KD were filtered out (retained RNAs shown in bold). In step 3, GDTRs and Non-GDTRs retained from step 2 were intersected with RNase H-resistant GABPA RIP-seq targets to prioritize GABPA binding (shown in bold). In step 4, DNA-interacting 5 kb bins for these RNAs were mapped using RADICL-seq. Finally, in step 5, DNA triplex target sites (TTSs) within the 5 kb RADICL bins were predicted for the corresponding triplex-forming RNAs (TFRs). **(i, j)** RADICL-seq RNA-DNA-bin contacts for the RNase H-resistant candidate groups (i) and GDRRs/Non-GDRRs (j). **(k, l)** Expression responses of candidate TTS-associated target genes after GABPA (k) or DDX41 (l) knockdown. **(m)** Number of selected TFR-containing transcripts with altered total RNA abundance after either knockdown. **(n)** Differentially regulated TTSs of Down-GDTRs upon siRNA-mediated knockdown of GABPA (G) or DDX41 (D). Log2 fold changes of the selected triplex target genes after knockdown are shown. CTL, scrambled siRNA. Error bars are defined as mean +/- SD. *p<0.05.

Next, we searched for candidate RNA-DNA triplex pairs associated with GABPA-sensitive target gene expression. Candidate discovery integrated dsDNA RNA immunoprecipitation followed by sequencing (dsDNA RIP-seq) in control and GABPA-depleted HUVECs, GABPA RIP-seq after RNase H or RNase A treatment, total RNA-seq after GABPA knockdown, RADICL-seq and TriplexAligner predictions (**Fig. 5g, h**). The dsDNA RIP-seq analysis identified RNase H-resistant RNAs with reduced dsDNA association after GABPA depletion (748 candidate RNAs were identified, termed as GABPA-dependent triplexes (GDTRs)) (**Supplementary Table 5**). Notably, increased association (151 up-GDTRs), or no assignment to either differential group (111 non-GDTRs) were also observed. After excluding transcripts whose total abundance changed in the siGABPA RNA-seq dataset, 620, 132 and 102 RNAs remained in these groups, respectively. Intersection with the RNase H-enriched versus RNase A-treated GABPA RIP-seq set retained 215 down-GDTRs, 22 up-GDTRs and 22 non-GDTRs (**Fig. 5h, Supplementary Table 6**). This filtering prioritized changes in dsDNA association that were not accompanied by a detectable change in total transcript abundance.

Experimentally supported RNA-DNA contacts from HUVEC RADICL-seq^22,46^ were then used to assign candidate genomic interaction regions to the retained RNAs. TriplexAligner^47^ predicted RNA triplex-forming regions (TFRs) and DNA triplex target sites (TTSs) within DNA regions associated with the corresponding 5 kb DNA RADICL-seq bins (**Fig. 5h**). The resulting candidate set was dominated by contacts involving down-GDTRs, whereas the comparator RNase H-sensitive RNA-DNA interaction class showed a different distribution (**Fig. 5i, j**). These analyses identify candidate TFR-TTS pairs supported by RNA-chromatin contact data and sequence compatibility, rather than demonstrating a triplex structure at every predicted site.

To prioritize candidates with potential regulatory relevance, genes associated with predicted TTSs were compared with the GABPA- and DDX41-knockdown transcriptomes (**Fig. 5k-n**). This analysis identified target-gene expression changes after both perturbations, while changes in the total abundance of the corresponding TFR-containing transcripts were more restricted (**Fig. 5m**). A list of candidate TFR-TTS pairs after the stringent selection process is provided in **Supplementary Table 7**. Two candidate pairs were selected for functional analysis: a TFR-containing *LAMC1* transcript paired with a *PIK3CG*-associated TTS, and a TFR-containing *HNRNPU* transcript paired with a *PRIM1*-associated TTS. Both *PIK3CG* and *PRIM1* were reduced after GABPA or DDX41 depletion in the transcriptome analysis (**Fig. 5n**), providing a common molecular output for subsequent experiments.

### Depletion of LAMC1 or HNRNPU reduced candidate target-gene expression and angiogenic function

To confirm the selection of the *LAMC1*-*PIK3CG* and *HNRNPU*-*PRIM1* TFR-TTS pairs, knockdown experiments were performed. RT-qPCR confirmed reduced *PIK3CG* and *PRIM1* expression after GABPA depletion, while the total RNA levels of *LAMC1* and *HNRNPU* showed no marked decrease (**Fig. 6a, b**). DDX41 knockdown likewise reduced *PIK3CG* and *PRIM1* without a corresponding reduction in the abundance of the TFR-containing transcript (**Fig. 6c, d**). These results support the selection of the two pairs from the integrated analysis and indicate that target-gene downregulation was not simply accompanied by loss of the candidate source transcripts.

**Figure 6.**
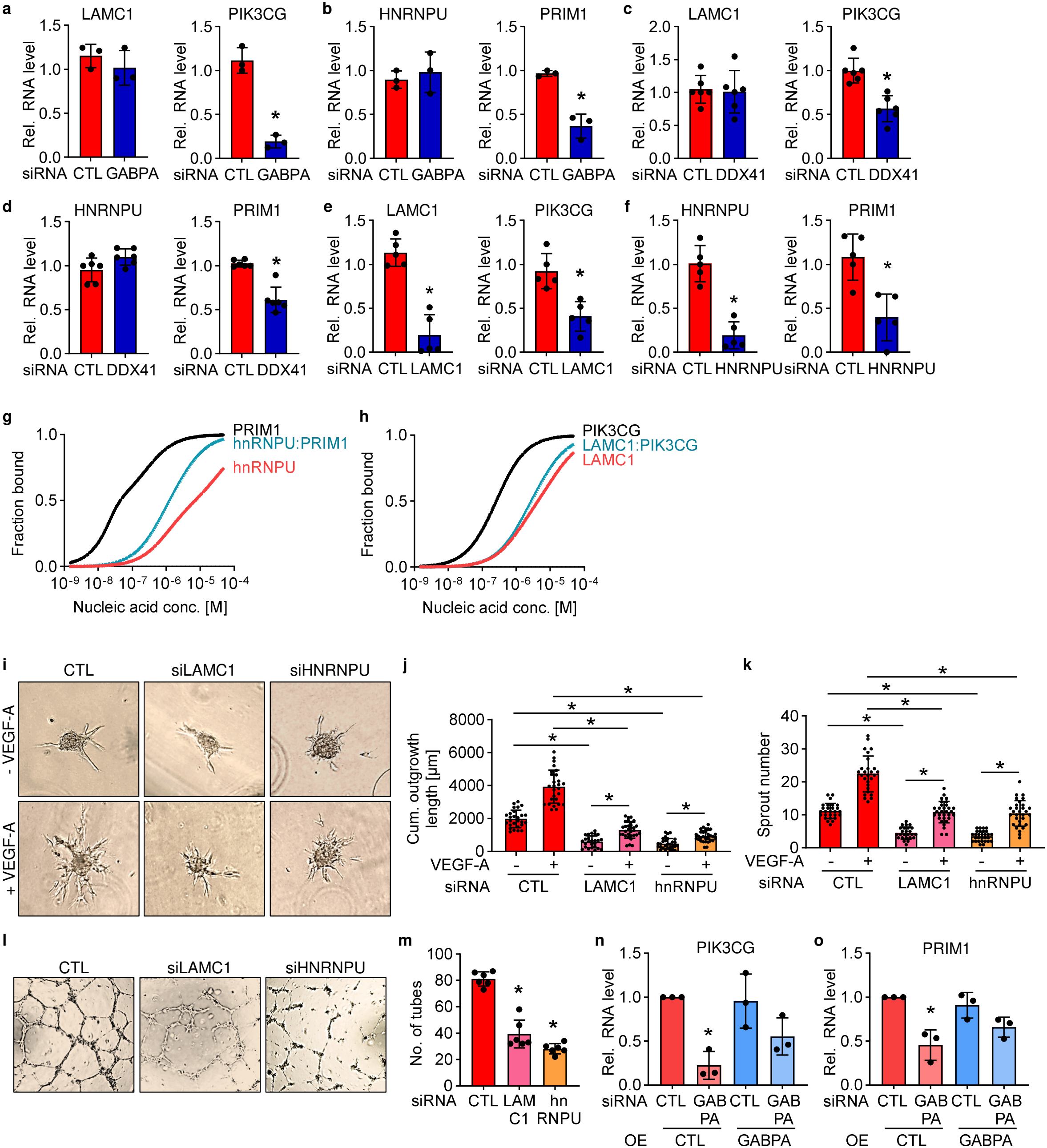
Functional and biochemical analyses of *LAMC1-PIK3CG* and *HNRNPU-PRIM1* candidates demonstrate their importance for endothelial angiogenic function. **(a, b**) RT-qPCR of *LAMC1* and *PIK3CG* (a) or *HNRNPU* and *PRIM1* (b) after GABPA knockdown; n=3, unpaired t-test. **(c, d)** The same transcript pairs after DDX41 knockdown; n=6, unpaired t-test. **(e, f)** RT-qPCR after *LAMC1* (e) or *HNRNPU* (f) knockdown. n=5, unpaired t-test. **(g, h)** MST of labeled GABPA-containing preparations with *HNRNPU* TFR RNA and *PRIM1*-associated DNA (g), or *LAMC1* TFR RNA and *PIK3CG*-associated DNA (h). Black, DNA oligonucleotide; red, TFR RNA; cyan, RNA-DNA triplex pair. Fitted fraction-bound curves are shown. Six technical replicate measurements were performed. (i-k) Spheroid outgrowth after *LAMC1* or *HNRNPU* knockdown without or with VEGF-A. Representative images shown in (i), cumulative sprout length in (j) and sprout number in (k); n=21-35. One-way ANOVA with Bonferroni post hoc test. **(l, m)** Matrigel network formation with representative images (l) and closed-loop counts (m). Unpaired t-test. **(n, o)** *PIK3CG* (n) and *PRIM1* (o) RT-qPCR in control- and GABPA-siRNA groups receiving control vector or the GABPA expression construct. n=3. Paired t-test. CTL, scrambled siRNA. Error bars are defined as mean +/- SD. *p<0.05.

We then tested whether depletion of the TFR-containing transcripts affected their proposed target genes. *LAMC1* knockdown reduced *PIK3CG* expression, and *HNRNPU* knockdown reduced *PRIM1* expression (**Fig. 6e, f**). Microscale thermophoresis measurements detected concentration-dependent changes in the thermophoretic response of labeled GABPA upon titration with *hnRNPU*-TFR RNA, *PRIM1*-TTS or *hnRNPU*-*PRIM1* triplexes (**Fig. 6g**) and a similar response was observed for *LAMC1*-TFR RNA, *PIK3CG*-TTS or *LAMC1*-*PIK3CG* triplexes (**Fig. 6h**), indicating that the GABPA-associated TFR-TTS triplex pairs respond differently compared with the individual samples. To assess the relevance of the candidate source genes to endothelial function, we examined spheroid outgrowth and Matrigel network formation assays after *LAMC1* or *HNRNPU* knockdown. Depletion of either transcript reduced cumulative sprout length and sprout number under basal conditions and after VEGF-A stimulation (**Fig. 6i-k**) as well as network formation (**Fig. 6l, m**). These experiments link the selected candidates to the endothelial angiogenic phenotype that originally motivated the GABPA analysis.

Finally, GABPA was re-expressed in the knockdown setting. The combined siRNA and overexpression experiment showed an apparent partial recovery of *PIK3CG* and *PRIM1* expression towards control levels (**Fig. 6n, o**), without a marked change in total *LAMC1* or *HNRNPU* RNA (**Supplementary Fig. 6a-d**). These observations are consistent with GABPA-sensitive regulation of the candidate target genes.

## Discussion

This study identified GABPA as a ubiquitously expressed endothelial transcription factor required for proliferative and angiogenic competence and linked its function to DDX41-associated nuclear assemblies. Depletion of GABPA and DDX41 impaired endothelial growth, spheroid sprouting and network formation, and altered overlapping cell-cycle and chromatin-associated gene programs, matching GABPA as required to control S-phase transition. Integration of nuclease-treated RNA immunoprecipitation with RNA-DNA contact maps and triplex prediction further identified candidate TFR-TTS pairs. Analyses of *LAMC1*-*PIK3CG* and *HNRNPU*-*PRIM1* provided functional support for the selected candidates at the levels of target-gene expression and endothelial behavior. The study links a candidate RNA-chromatin regulatory component, DDX41, into the analysis of an established ETS transcription factor, GABPA.

The endothelial phenotype extends the recognized role of GABPA in proliferative control. Earlier work has established a requirement of GABP for entry into S phase^13^, and GABPA has also been implicated in early developmental transcriptional programs^12,14^. In HUVEC, GABPA expression was maintained across diverse perturbations, while depletion impaired several functions required for angiogenic growth. The reduced S-phase fraction and repression of replication-associated transcripts provide a coherent explanation for part of the angiogenic phenotype and the accompanying loss of histone transcripts should be interpreted within this cell-cycle context. Although histone gene expression was particularly sensitive to GABPA depletion, the present data do not establish direct control of each affected histone locus or demonstrate that histone loss is the initiating cause of impaired sprouting.

The association with DDX41 suggested a mechanism by which GABPA-containing transcriptional assemblies could interface with RNA-dependent nuclear processes. Co-immunoprecipitation, PLA and overlapping complexome profiles support this association through complementary approaches. Persistence of co-migration after DNase I treatment makes exclusive DNA bridging unlikely, while remaining compatible with RNA- or additional protein-mediated contacts. Phylogenetic profiles indicate that GABPA, DDX41 and GABPB1 were present in the last common ancestor of the bilaterians, and that GABPA was absent in the nematodes. This could argue for an evolutionarily ancient complex, but interaction studies in other species than *Homo sapiens* need to be performed. Domain-focused AlphaFold3 models identify possible interfaces, but variable confidence across constructs and reliance on isolated regions prevent a definitive assignment of full-length complex architecture. Functionally, DDX41 loss recapitulated several GABPA-sensitive endothelial phenotypes and affected overlapping transcriptional modules. The incomplete overlap also indicates that the two proteins retain distinct regulatory functions. These observations support cooperation within a broader nuclear regulatory network without establishing the order of recruitment or requiring that all effects of either knockdown arise from the same complex.

DDX41 has established functions in RNA processing^48^ and RNA-DNA hybrid unwinding^49^. In hematopoietic cells, DDX41 coordinates splicing with transcriptional elongation and limits R-loop-associated replication stress^24^. Proximity proteomics and biochemical studies have independently implicated DDX41 in opposing promoter-associated R-loop accumulation^50^. We speculated that these activities contribute to the proliferative and transcriptional changes observed in endothelial cells. Our imaging experiments addressed a more specific relationship: DDX41 depletion reduced GABPA-S9.6 proximity while leaving GABPA-dsDNA proximity largely preserved. This selective change did not establish a reduction in total cellular R-loops after DDX41 loss. Moreover, S9.6 staining can include recognition of cellular RNA, making nuclease controls important for structural interpretation^51^. Accordingly, the S9.6 data provide context for the GABPA-associated nuclear assemblies, whereas the triplex candidate analysis is based on a separate integration of nuclease-resistant RNA associations, contact maps and sequence prediction.

The TFR-TTS discovery strategy narrowed a large set of RNA-chromatin associations to candidates supported by several complementary lines of evidence. Excluding transcripts with altered total RNA abundance reduced one source of confounding in the dsDNA RIP-seq comparison. Intersection with GABPA-associated RNAs added a protein-association criterion, and RADICL-seq restricts predictions to experimentally supported contact regions. TriplexAligner then supplies sequence-level hypotheses for pairing an RNA region with a DNA site^47^. None of these components alone proves an RNA-DNA triplex, and RNase H resistance can also occur in RNA-containing assemblies maintained through protein interactions. In addition, failure to detect differential expression is not an equivalence test for unchanged RNA abundance. The value of the combined analysis is therefore its ability to prioritize focused, biologically testable TFR-TTS pairs. This approach complements studies in which individual endothelial or cardiovascular lncRNAs regulate chromatin-associated processes^19–21^.

*LAMC1*-*PIK3CG* and *HNRNPU*-*PRIM1* illustrate the functional potential of the selected pairs. *PIK3CG* encodes the p110γ catalytic subunit of PI3K, which has an established role in endothelial regeneration and vascular repair after inflammatory injury^52^. *PRIM1* encodes the catalytic subunit of DNA primase required for RNA-primer synthesis during genome replication^53^, placing this candidate target within the replication-associated program affected by GABPA depletion. Each target gene responded to GABPA, DDX41 and the corresponding source-transcript knockdown, whereas total *LAMC1* and *HNRNPU* RNA did not show a matching decrease after GABPA or DDX41 depletion. It also raises the possibility that protein-coding transcripts contribute regulatory RNA regions to endothelial gene control, extending candidate discovery beyond annotated lncRNAs. However, because LAMC1 and HNRNPU encode also proteins, their siRNA-mediated depletion does not distinguish RNA-mediated effects from consequences of losing the encoded proteins.

The experiments were performed in primary cultured HUVECs and establish an *in vitro* connection between GABPA, DDX41, candidate RNA-chromatin interactions and endothelial angiogenic behavior. The results did not define the contribution of the identified pairs to vessel growth *in vivo*. Reduced proliferation may also contribute to the scratch-wound closure and network-formation phenotypes, and the precise link between *PIK3CG* or *PRIM1* expression and the observed angiogenic defects remains to be determined. Within these limits, the data support a model in which GABPA-dependent transcriptional competence and DDX41-associated RNA regulation converge on endothelial growth programs. The *LAMC1*-*PIK3CG* and *HNRNPU***-***PRIM1* TFR-TTS pairs provide concrete entry points for resolving the RNA-dependent component of this regulation.

## Methods

### Materials

The following reagents were used: Human recombinant VEGF-A 165 (R&D, 293-VE), RNase A (Thermo Fisher, EN0531) and RNase H (NEB, M0297L). Primary antibodies included Anti-beta-actin (Sigma-Aldrich, A1978), Anti-dsDNA [35I9 DNA] (Abcam, ab27156), Anti-DNA-RNA Hybrid [S9.6] (Kerafast, ENH001), Anti-GABPA (Proteintech, 21542-1-AP), Anti-GABPB1 (Proteintech, 12597-1-AP), Anti-DDX41 (Santa Cruz Biotechnology, sc-166225; Thermo Fisher Scientific, 51428-MSM2-P0) and Anti-FLAG M2 antibody, Mouse monoclonal 1 (Sigma-Aldrich, F1804).

### Cell culture

Pooled human umbilical vein endothelial cells (HUVECs) were purchased from PromoCell (C-12203, Lot No. 474Z010, 471Z011, 466Z022, 510Z020, 518Z025, 511Z011, Heidelberg, Germany) and originate from the vein of the umbilical cord of pooled donors (474Z010: 2 males, 1 female; 471Z011: 2 males, 2 females; 466Z022: 2 males, 1 female; 510Z020: 2 males, 1 female; 518Z025: 2 males, 1 female; 511Z011: 1 male, 2 females). HUVECs were cultured in a humidified atmosphere of 5% CO_2_ at 37 °C. Gelatin-coated (Sigma-Aldrich, G1890, USA) dishes were used to culture the cells. Endothelial growth medium (EGM), consisting of endothelial basal medium (EBM) supplemented with human recombinant epidermal growth factor (EGF), EndoCGS-Heparin (PeloBiotech, Germany), 8% fetal calf serum (FCS) (S0113, Biochrom, Germany), penicillin (50 U/ml) and streptomycin (50 µg/ml) (15140-122, Gibco/ Lifetechnologies, USA) was used. For each experiment, at least three different batches of HUVEC from passage 3 were used.

### RNA isolation, reverse transcription and RT-qPCR

Total RNA isolation was performed with the RNA Mini Kit (Bio&SELL). Reverse transcription was performed with SuperScript III Reverse Transcriptase (Thermo Fisher, 18080085) and oligo(dT)_23_ (Sigma, O4387) together with random hexamer primers (Promega, C1181). cDNA amplification was measured with RT-qPCR using ITaq Universal SYBR Green Supermix and ROX as reference dye (Bio-Rad, 1725125) in an AriaMX cycler (Agilent). Relative expression of target genes was normalized to ß-*actin*. Expression levels were analyzed by the delta-delta Ct method with the AriaMX v1.7 qPCR software (Agilent). The following oligonucleotides were used for amplification: β-actin forward 5’-AAA GAC CTG TAC GCC AAC AC-3’ and reverse 5’-GTC ATA CTC CTG CTT GCT GAT-3’; GABPA forward 5’-CAG AAC AGG AAA CAA TGG CC-3’ and reverse 5’-AAG AAA TGC AGT CTC GAG CG-3’; DDX41 forward 5’-GGC AGC TAC TGC TCC AGA A-3’ and reverse 5’-CTG TCC TGC TGC TCT TCC TC-3’; POU3F1 (OCT6) forward 5’-CAA GAA GCG CAC GTC CAT CG-3’ and reverse 5’-TCT GCC AAG CCG GTG ATC TC-3’; E2F2 forward 5’-CGT CCC TGA GTT CCC AAC C-3’ and reverse 5’-GCG AAG TGT CAT ACC GAG TCT T-3’; CDK2 forward 5’-GCT GGC GCT TCA TGG AGA AC-3’ and reverse 5’-TAC TGG GCA CAC CCT CAG TC-3’; LAMC1 forward 5’-AGT ATG TCT TCA GGC TCC AT-3’ and reverse 5’-ACT GTA TGT CCC ACG TAT CT-3’; PIK3CG forward 5’-TGC ATCT GGA TAT GAA GGG A-3’ and reverse 5’-GCC CTA TGC GAC CTG ATA-3’; PRIM1 forward 5’-TCA ACT ACG GTG GAG TGA TA-3’ and reverse 5’-CTG CAT CTC CTT TTC CAG AT-3’ and HNRNPU forward 5’-AAA ACA GAA CAG AAA GGC GG-3’ and reverse 5’-AGG AGA TTT GGC TCT GCT AT-3’.

### siRNA-mediated knockdown and overexpression

HUVEC were seeded the day before transfection and transfected at 80-90% confluence using Lipofectamine RNAiMAX (Thermo Fisher Scientific, 13778150) according to the manufacturer’s instructions. The following stealth siRNA was used: siGABPA (Thermo Fisher Scientific, HSS103906), two siDDX41 (Thermo Fisher Scientific, HSS182038 (used as main siRNA), HSS122183 (used as alternative siRNA), siLAMC1 (Thermo Fisher Scientific, HSS105958), sihnRNPU (Thermo Fisher Scientific, HSS104918). As negative control, scrambled Stealth RNAi Med GC (Thermo Fisher Scientific, 12935300) was used. All siRNA experiments were performed for 48 h.

For overexpression of GABPA, transfection of the pCMV6-GABPA-Myc-DDK (Origene, RC206300, RefSeq NM_002040) was performed by electroporation. HUVECs were resuspended in electroporation E2 buffer and plasmids were electroporated into the cells using the NEON electroporation system (Invitrogen) with four impulses (1400 V and 20 ms per pulse). At the next day fresh full growth media was added. Cells were incubated for 24 h and subsequently prepared for the next experiments.

### Nuclear lysis, protein isolation and western analyses

For nuclear isolation, cells were resuspended in buffer A1 (10 mM HEPES pH 7.6, 10 mM KCl, 0.1 mM EDTA pH 8.0, 0.1 mM EGTA pH 8.0, 1 mM DTT and 0.2x protease inhibitor (cOmplete™ protease inhibitor cocktail, Roche, 11836170001)) and incubated on ice for 15 min. Nonidet was added to a final concentration of 0.75% and cells were centrifuged (1 min, 4 °C, 16,000 g). The pellet was washed twice in buffer A1, lysed in buffer C1 (20 mM HEPES pH 7.6, 400 mM NaCl, 1 mM EDTA pH 8.0, 1 mM EGTA pH 8.0, 1 mM DTT and 0.2x protease inhibitor (cOmplete™ protease inhibitor cocktail, Roche, 11836170001)) and centrifuged (5 min, 4 °C, 16,000 g). The supernatant was used for subsequent experiments.

For western analysis, protein concentrations of the supernatant were determined with the Bradford assay. The cell extract was boiled in Laemmli buffer and equal amounts of protein were separated with SDS-PAGE. The gels were blotted onto a nitrocellulose membrane and blocked in Rotiblock (Carl Roth, Germany). After incubation with the first antibody, infrared-fluorescent-dye-conjugated secondary antibodies (LI-COR, Bad Homburg, Germany) were used and signals detected with an infrared-based laser scanning detection system (Odyssey Classic, LI-COR, Bad Homburg, Germany). Images were acquired with the Image Studio Ver 5.2 software (LI-COR).

### Immunoprecipitation (IP) for western blot and LC-MS analysis

A total of 3 x 10^6^ HUVEC were used per sample. Nuclear extracts were prepared using buffer A1 (10 mM HEPES pH 7.9, 10 mM KCl, 0.1 mM EDTA pH 8.0, 0.1 mM EGTA pH 8.0, 1 mM DTT and 0.2x protease inhibitor cocktail (cOmplete™ protease inhibitor cocktail, Roche, 11836170001)) and buffer C1 (20 mM HEPES pH 7.9, 0.4 M NaCl, 1 mM EDTA pH 8.0, 1 mM EGTA pH 8.0, 1 mM DTT and 0.2x protease inhibitor cocktail (cOmplete™ protease inhibitor cocktail, Roche, 11836170001)). 10% of each nuclear extract was retained as input. Extracts were pre-cleared with 10 µl of Protein A and Protein G Dynabeads (Invitrogen), then incubated overnight at 4 °C with control IgG (Diagenode, C15400001, 3 µg), anti-GABPA (Proteintech, 21542), or anti-DDX41 (Thermo Fisher Scientific, 51428-MSM2-P0). Antibody-bound complexes were captured with 30 µl of Protein A and Protein G Dynabeads for 2 h and washed three times with buffer C1.

For western analysis, beads were boiled in Laemmli buffer and subjected to SDS-PAGE.

For LC-MS analysis, beads were washed with 20 mM Tris-HCl and transferred to fresh tubes. Bound proteins were reduced, alkylated and digested with trypsin, and peptides were purified on C18/SCX StageTips ^54^. Peptides were analyzed by data-dependent acquisition on a Q Exactive Plus mass spectrometer (Thermo Fisher Scientific) coupled to an UltiMate 3000 nano-HPLC. Data were processed with MaxQuant 2.0.3.0 ^55^ against the human UniProt reference proteome (FDR < 1%, LFQ). Statistical analysis was performed in Perseus ^56^.

### RNA immunoprecipitation with anti-GABPA and anti-dsDNA antibodies

To isolate RNAs associated with GABPA or dsDNA, RNA immunoprecipitations (RIP) followed by RNA-seq (RIP-seq) were performed in biological triplicates using 3 × 10⁶ HUVECs per sample. Cells were washed once with Hanks buffer and UV-crosslinked on ice at 254 nm (0.150 J/cm² for 30 s) using a Spectrolinker XL-1000 UV Crosslinker and scraped twice in 500 µl Hanks buffer. For nuclear extraction, cells were pelleted (1,000 g at 4 °C for 4 min), resuspended in buffer A1 (10 mM HEPES pH 7.9, 10 mM KCl, 0.1 mM EDTA pH 8.0, 0.1 mM EGTA pH 8.0, 1 mM DTT + 0.2x protease inhibitor cocktail), and incubated on ice for 15 min. Nonidet was added to a final concentration of 0.75 % and cells were centrifuged (1 min, 4 °C, 16000 xg). The nuclear pellet obtained was washed with buffer A1 and then resuspended in buffer C1 (20 mM HEPES pH 7.9, 0.4 M NaCl, 1 mM EDTA pH 8.0, 1 mM EGTA pH 8.0, 1 mM DTT + protease inhibitors) and agitated at 1,400 rpm for 15 min at 4°C. Further, the samples were centrifuged at 12,000 × g for 5 min, and then the supernatant containing the nuclear extract was collected. Buffer C2 (20 mM HEPES pH 7.9, 1 mM EDTA pH 8.0, 1 mM EGTA pH 8.0, 1 mM DTT + 0.2x protease inhibitors) was added to the supernatant. Ten percent of this diluted nuclear extract was retained as input control.

For immunoprecipitation, 100 µl of pre-washed Protein A Dynabeads (Invitrogen, 10002D) were incubated with 2 µg of the respective antibody at RT, added to the nuclear extract and rotated overnight at 4 °C. Samples were placed on a magnetic bar and the lysate discarded. GABPA RIP used anti-GABPA (Proteintech, 21542-1-AP) or control IgG (Abcam, ab175651) in the presence or absence of RNase H/A (New England Bio Labs, M0297L; Thermo Fisher Scientific, EN0531). DsDNA-RIP used anti-dsDNA antibody (Abcam, ab27156) under control-siRNA (siScr) or GABPA-siRNA (siGABPA) conditions. Following IP, beads were washed twice with high-salt buffer (5 mM Tris-HCl pH 7.4, 1 M NaCl, 1 mM EDTA, 0.5% sodium deoxycholate and 1% NP-40) and twice with PNK buffer (20 mM Tris-HCl pH 7.4, 10 mM MgCl₂ and 0.2% Tween-20). Where indicated, bead-bound complexes were treated with 2 µl of RNase H (New England Bio Labs, M0297L) for 45 min at 37 °C.

For elution of RNA, the QIAzol lysis reagent (Qiagen, 79306) was used. 1 ml QIAzol was added to the beads and incubated at RT for 10 min, followed by addition of 400 µl chloroform, vortexing for 10 s, incubation for 10 min at RT, and centrifugation at 12,000 × g for 15 min at 4°C. Approximately 500 µl of the upper aqueous phase was transferred to a fresh tube and 2 µl of glycogen (GlycoBlue Coprecipitant, ThermoFisher, AM9515) was added. Afterwards, 500 µl isopropanol was added and samples were inverted multiple times and incubated for 10 min at RT. RNA was pelleted by centrifugation at 12,000 × g for 10 min at 4°C, washed with 1 ml of 75% ethanol, and again centrifuged at 7,500 × g for 5 min at 4°C. Pellets were dried and resuspended in 30 µl of nuclease-free water. RNA concentrations were quantified using a NanoDrop spectrophotometer, and samples were immediately stored at -20°C prior to sequencing.

### Spheroid outgrowth assay

Spheroid outgrowth assays in HUVEC were performed as described in ^57^. Stimulation of Spheroids was performed with VEGF-A 165 (30 ng/ml) for 16 h. An Axiovert135 microscope (Carl Zeiss) was used to generate images. Cumulative sprout lengths and sprout numbers were quantified by analysis with the AxioVision software (Carl Zeiss, SE64 Rel. 4.9).

### Tube formation assay

To evaluate angiogenic capacity in vitro, µ-Slide Angiogenesis chambers (ibidi, 81506) were coated with 10 µl of Matrigel (Corning, CLS356231) per well and polymerized at 37°C in a humidified 5% CO₂ incubator for 30 min. After 48 h post-siRNA transfection, control and knockdown HUVECs (n=3 biological replicates) were trypsinized and resuspended in EBM supplemented with 1% FCS and 30 ng/ml basic fibroblast growth factor (bFGF; Thermo Fisher, 100-18B-10UG). Cells were seeded onto the Matrigel-coated wells at a density of 1.5 × 10⁴ cells in 50 µl per well and incubated for 16 h at 37°C in a humidified 5% CO₂ atmosphere. Images were acquired using an Axiovert 135 microscope (Carl Zeiss), and angiogenic capacity was quantified by counting the number of closed tubular loops per well.

### Proliferation assay

To assess population growth after siRNA transfection, HUVEC were trypsinized 24 h after transfection and seeded at 2,000 cells per well in 100 µl EGM in 0.2% gelatin-coated 96-well plates. On the following day, the medium was replaced with 200 µl EGM containing Incucyte Nuclight Rapid Red Dye (Sartorius, 4717; 1:2,000). Plates were imaged every 3 h for 120 h using an Incucyte S3 live-cell analysis system (Sartorius). Red nuclear-object counts were quantified with Incucyte 2022B Rev2 software and used as a readout of population growth.

### Scratch wound assay

Scratch-wound closure was assessed using the Incucyte S3 live-cell analysis system (Sartorius). At 24 h after siRNA transfection, HUVEC were trypsinized and seeded at 30,000 cells per well in 100 µl EGM in 0.2% gelatin-coated 96-well plates. The following day, a uniform scratch was introduced using an Incucyte 96-Well WoundMaker, and the medium was replaced with 200 µl fresh EGM per well. Plates were equilibrated in the Incucyte S3 system for 30 min and imaged hourly for 16 h. Relative wound density was quantified using the Scratch Wound Analysis module in Incucyte 2022B Rev2 software.

### Cell cycle analysis

To assess cell cycle progression following GABPA knockdown, bromodeoxyuridine (BrdU) incorporation combined with propidium iodide (PI) staining was performed by flow cytometry in HUVECs. Control (Scr) and GABPA knockdown (siGABPA) HUVECs were labeled with 10 µM BrdU (Med Chem Express, HY-15910) for 1 h at 37°C in a humidified 5% CO₂ incubator. Following incubation, cells were harvested by trypsinization, pelleted by centrifugation at 500 × g for 10 min at RT, washed with cold PBS, and fixed in 1 ml of 70% cold ethanol for 30 min at 4°C. Fixed cells were subsequently pelleted by centrifugation at 500 × g for 10 min at 4°C, and genomic DNA was denatured by resuspending the pellet in 1 ml of 2 M HCl containing 0.5% Triton X-100 for 30 min at RT with gentle shaking. After centrifugation at 500 × g for 10 min at 4°C, the supernatant was discarded, and the reaction was neutralized by resuspending in 1 ml of 0.1 M Na₂B₄O₇ (pH 8.5) for 2 min at RT. Post neutralization, cells were pelleted again by centrifugation at 500 × g for 10 min at 4°C, resuspended in staining buffer (1% BSA/PBS and 0.5% Tween-20) containing 5 µl of Alexa Fluor® 488 anti-BrdU antibody (BioLegend, 364106) for 20 min at 4°C in the dark to a final cell density of 1 × 10⁷ cells/ml.

Afterwards, cells were pelleted by centrifugation at 500 × g for 10 min at 4°C, washed once with 1% BSA/PBS, and centrifuged again (same conditions). The resulting pellet was resuspended in propidium iodid (PI) staining solution containing 10 µg/ml PI (Thermo Scientific, BMS500PI) and 20 µg/mL RNase A (ThermoFisher, EN0531) in 1% BSA/PBS and incubated for 20 min at 4°C in the dark. Finally, cells were pelleted by centrifugation at 500 × g for 10 min at 4°C and resuspended in 200 µl of FACS buffer containing 10 µg/ml PI. Fluorescence signals were acquired in the Alexa Fluor 488 and PI channels on a Sony SH800S Cell Sorter (Sony Biotechnology), and the cell cycle phase distributions (G0/G1, S, and G2/M) were analyzed using FlowJo v10 software (BD Biosciences).

### RNA-seq after GABPA and DDX41 knockdown

Total RNA was isolated and purified from HUVEC using the RNA Mini Kit according to the manufacturer’s protocol (Bio&SELL, Germany). RNA concentration and quality were determined before library preparation. Equal amounts of RNA were used for subsequent RNA-seq library construction. RNA and library preparation integrity were verified with LabChip Gx Touch (Perkin Elmer). RNA amounts were normalized and 1 µg of total RNA was used as input for the Watchmaker RNA Library Prep Kit with Polaris™ Depletion according to the manufacturer’s protocol (Watchmaker Genomics). Sequencing was performed on the AVITI platform (Element Bio) using CloudbreakFS-High-150Cycles flowcell with a 2× 76bp paired-end setup.

Trimmomatic version 0.39 was employed to trim reads after a quality drop below a mean of Q15 in a window of 5 nucleotides and keeping only filtered reads longer than 15 nucleotides^58^. Reads were aligned versus Ensembl human genome version hg38 (Ensembl release 109) with STAR 2.7.11b^59^. Alignments were filtered to remove duplicates with Picard 3.4.0 (Picard: A set of tools (in Java) for working with next generation sequencing data in the BAM format, https://broadinstitute.github.io/picard/), multi-mapping, ribosomal, or mitochondrial reads. Gene counts were established with featureCounts 2.0.4 by aggregating reads overlapping exons on the correct strand excluding those overlapping multiple genes^60^. The raw count matrix was normalized with DESeq2 version 1.48.2^61^. Contrasts were created with DESeq2 based on the raw count matrix. Genes were classified as significantly differentially expressed at average count > 5, multiple testing adjusted p-value < 0.05, and -0.3 < log2FC > 0.3. The Ensembl annotation was enriched with UniProt data^62^.

### Gene Ontology analysis

Gene Ontology enrichment and protein class analyses were performed using the PANTHER Classification System. Biological process enrichment was assessed using PAN-GO annotations, whereas protein class enrichment was based on the PANTHER protein class ontology.^40,41^ Up- and downregulated gene sets were analyzed separately where indicated. Enrichment results are reported with multiple-testing-adjusted P values.

### Complexome Profiling

HUVECs were washed and scraped in Hanks’ solution, pelleted (17,000 × *g,* 4 °C) and resuspended in 200 µl buffer A (10 mM HEPES pH 7.9, 10 mM KCl, 0.1 mM EDTA pH 8.0, 0.1 mM EGTA pH 8.0). After 15 min on ice, NP-40 was added, samples were vortexed and nuclei were pelleted (17,000 × *g*, 4 °C, 60 sec). Nuclei were extracted in 200 µl buffer C (20 mM HEPES pH 7.9, 0.3 M NaCl, 2.5 mM MgCl_2_, 0.5 mM CaCl_2_, 1% NP-40, 0.1 mM DTT, PMSF, protease inhibitor mix) for 15 min at 4 °C with shaking, and the supernatant after centrifugation (4 °C, 5 min) was used as nuclear extract. Extracts were treated with or without DNase I (Thermo Scientific) for 30 min at 22 °C and quenched. Approximately 50 µg protein per sample was supplemented with Ponceau S/glycerol and separated on a 4-16% acrylamide gradient high-resolution clear-native gel (14 x 14 cm) in a cold room. Gels were fixed (50% methanol, 10% acetic acid, 10 mM ammonium acetate) and stained with Coomassie (0.025% Serva Blue G, 10% acetic acid). Each lane was cut into 48 equal fractions (fraction 1 = bottom/lowest apparent mass) into 96-well filter plates. Gel pieces were destained (60% methanol, 50 mM ammonium bicarbonate), reduced with 10 mM DTT (1 h, 56 °C), alkylated with 30 mM iodoacetamide (45 min) and digested with sequencing-grade trypsin (Promega) for 16 h at 37 °C in 50 mM ammonium bicarbonate, 0.01% ProteaseMAX and 1 mM CaCl_2_. Peptides were eluted with 30% acetonitrile/3% formic acid, dried and resolubilized in 1% acetonitrile/0.5% formic acid. LC-MS/MS was performed on a Q Exactive Plus (Thermo Scientific) coupled to an UltiMate 3000 nanoHPLC with a Nanospray Flex source. Peptides were loaded on a C18 precolumn and separated on an in-house packed 15 cm x 100 µm emitter (3 µm ReproSil C18, Dr. Maisch) at 300 nl/min with a 35 min gradient from 4% to 25% acetonitrile in 0.1% formic acid, followed by 25-50% in 5 min and 50-99% in 1 min (60 min total method). Data were acquired in DDA mode: MS1 at a resolution of 70,000, m/z 300-2000, AGC 3e6, maximum injection time 65 ms; top 20 precursors (charge 2-8, isolation 2.0 m/z) fragmented by HCD at NCE 30, MS2 at 17,500 resolution, AGC 1e5, maximum injection time 65 ms, dynamic exclusion 30 sec.

All raw files were processed together in MaxQuant v2.0.3.0 with the Andromeda search engine against the human UniProt reference proteome (UP000005640, canonical and isoforms, downloaded 5 Feb 2024) ^63^ plus MaxQuant default contaminants. Enzyme was Trypsin/P with up to 2 missed cleavages and a minimum peptide length of 6. Carbamidomethylation of cysteine was set as fixed modification. Oxidation of methionine, protein N-terminal acetylation and deamidation of asparagine/glutamine were variable modifications. Peptide-spectrum match, protein and site FDR were set to 1% using a reverted decoy database. MS/MS tolerance was 20 ppm (FTMS)-all other search parameters were MaxQuant defaults. Match between runs (matching window 1 min, alignment window 20 min) and second-peptide search were enabled. Proteins were quantified by iBAQ using razor and unique peptides. Each gel fraction was defined as a separate experiment. Reverse hits and contaminants were removed. Complexome profiles were aligned and normalized with COPAL ^64^ and inspected in Excel. Apparent molecular masses were calibrated using a set of known membrane and soluble human protein complexes, mainly of mitochondrial localization.

### Immunofluorescence

To examine target-protein localization and S9.6 immunoreactivity, HUVEC seeded in 8-well µ-Slides (ibidi) were fixed with 250 µl of 4% paraformaldehyde (Roth) for 10 min, quenched with 2% glycine in PBS for 10 min and permeabilized with 0.05% Triton X-100 in PBS for 10 min. Each step was followed by two PBS washes. After blocking in 3% BSA in PBS for 30 min, cells were incubated overnight at 4 °C with primary antibodies diluted in blocking buffer: S9.6 (Kerafast, ENH001; 1:50), anti-GABPA (Proteintech, 21542-1-AP; 1:100), anti-DDX41 (Thermo Fisher Scientific, 51428-MSM2-P0; 1:100) or anti-GABPB1 (Proteintech, 12597-1-AP; 1:100).

Cells were washed three times with 0.3% Tween-20 in PBS and incubated with fluorophore-conjugated secondary antibody Alexa Fluor 647-conjugated donkey anti-rabbit secondary antibodies (Invitrogen, A31573) (1:500 in 3% BSA in PBS) for 30 min at room temperature in the dark. Nuclei were stained with DAPI (1:200 in 0.3% Tween-20 in PBS) for 10 min, followed by two washes with 0.3% Tween-20 in PBS and two with PBS. Images were acquired using a Zeiss LSM 800 confocal laser scanning microscope and visualized using ZEN 2012 (blue edition) software (Carl Zeiss Microscopy GmbH, Jena, Germany).

### Proximity ligation assay

To study RNA:DNA-protein and protein-protein proximity and subcellular localization, a proximity ligation assay (PLA) was performed using Duolink In Situ Detection Reagents Orange (Sigma-Aldrich, DUO92007) and Duolink in-situ wash buffers (DUO82046, DUO82048). Control (Scr, Thermo Fisher Scientific, 12935300), DDX41 knockdown (siDDX41, Thermo Fisher Scientific, HSS122183), or wild-type HUVECs were seeded into 8-well µ-Slides (ibidi). On the following day, cells were fixed directly in culture medium with 250 µl of 4% paraformaldehyde/PBS (PFA; Roth) for 10 min at room temperature, quenched with 2% glycine/PBS for 10 min. Cells were then permeabilized using 0.05% Triton X-100/PBS for 10 min and blocked with 250 µl of Duolink® Blocking Solution for 60 min.

Primary antibodies targeting RNA:DNA hybrids (S9.6; Kerafast, ENH001), dsDNA (Abcam, ab27156), GABPA (Proteintech, 21542), DDX41 (Thermo Fisher Scientific, 51428-MSM2-P0), or GABPB1 (Proteintech, 12597-1-AP) were pre-incubated in blocking buffer (1:10), diluted 1:50 in Duolink Antibody Diluent, and applied (125 µl per well) overnight at 4 °C. After washing with 0.3% Tween-20 (in PBS) and PBS, cells were incubated with 120 µl per well of diluted 1:5 in Antibody Diluent and pre-incubated for 20 min Duolink PLA Probe Anti-Rabbit PLUS (DUO92002) and Anti-Mouse MINUS (DUO92004) for 60 min at 37 °C. Ligation and rolling-circle amplification were performed according to the manufacturer’s instructions. Cells were stained with DAPI and imaged using an LSM 800 confocal microscope (Zeiss). Single-primary-antibody reactions served as PLA controls.

### Integrated RNA-chromatin analysis and TFR-TTS prediction

dsDNA RIP-seq was integrated with total RNA-seq after GABPA knockdown, GABPA RIP-seq, HUVEC RADICL-seq and TriplexAligner predictions to identify candidate RNA TFR-DNA TTS pairs. The workflow prioritized RNase H-resistant dsDNA-associated RNAs that were also recovered in GABPA RIP and had experimentally supported genomic contact regions. The terms GDTR and non-GDTR are used operationally for candidate classes and do not imply structural validation of every RNA-DNA interaction.

dsDNA RIP-seq was performed in control and GABPA-depleted HUVEC, with or without RNase H treatment, as described above. For the contrast of control relative to GABPA knockdown in RNase H-treated samples, RNAs with log₂ fold change (log₂FC) ≥ 0.25 and adjusted P ≤ 0.05 were classified as down-GDTRs, indicating lower dsDNA association after GABPA depletion. RNAs with log₂FC ≤ -0.25 and adjusted P ≤ 0.05 were classified as up-GDTRs. The non-GDTR reference group comprised RNase H-resistant control-associated RNAs not assigned to either differential group, using the reported RNase H-treated-versus-untreated control criterion of log₂FC ≥ -0.25 and P ≤ 0.05. This operational group was not interpreted as evidence of equivalent binding between knockdown and control.

To reduce confounding by total RNA abundance, the three RNA groups were compared with the GABPA-knockdown versus control total RNA-seq dataset. Transcripts with adjusted P ≤ 0.05 in this expression analysis were excluded from subsequent candidate discovery. This exclusion prioritized RNAs without a detected expression change and was not treated as an equivalence test for unchanged abundance.

The retained RNA sets were intersected with GABPA RIP-seq candidates enriched in RNase H-treated relative to RNase A-treated samples (log₂FC ≥ 0.80 and adjusted P ≤ 0.05). This comparison selected RNAs associated with GABPA under RNase H-resistant, RNase A-sensitive conditions. RIP enrichment was interpreted as association with a GABPA-containing assembly rather than proof of direct protein–RNA contact.

Publicly available RADICL-seq RNA-DNA interaction data (GSE273203)^46^ from HUVECs were processed with the RADIAnT^22^ Snakemake pipeline. Ribosomal RNA was depleted with BBDuk (distributed as part of the BBTools suite, available at: https://github.com/bbushnell/BBTools) against the SILVA^65^ SSU/LSU reference (release 138). Reads were aligned to the hg38 (GENCODE v47) genome assembly using STAR (v2.7.10)^59^. The genome was divided into 5 kb bins, DNA reads were assigned to genome bins, RNA reads to genes using BEDtools^66^. Interaction counts were pooled across three replicates before RADIAnT interaction calling. Interactions with adjusted P < 0.05 and at least 10 supporting RADICL-seq reads were retained. Genomic contact regions were then extracted for RNAs retained after the RIP-seq intersection.

For each retained RNA-DNA-bin interaction, TriplexAligner^47^ was used to predict candidate RNA TFRs and DNA TTSs within the experimentally supported 5 kb DNA region. RNA sequences were retrieved from Ensembl using the MANE Select transcript where available. Otherwise, sequences were retrieved from the Ensembl non-coding RNA reference, with the longest matching transcript selected when multiple candidates were present. Predicted TFR-TTS pairs were retained as sequence-based candidates for downstream annotation and prioritization.

Predicted TTSs were annotated on GRCh38 using ChIPseeker^67^ and TxDb.Hsapiens.UCSC.hg38.knownGene to identify genomic context, nearby genes and distance to transcription start sites. Genes associated with predicted TTSs were compared with the GABPA- and DDX41-knockdown RNA-seq datasets. Genomic proximity and annotation were used to prioritize candidate target genes and were not interpreted as proof that a predicted TTS directly regulates the assigned gene.

### Microscale thermophoresis

For native elution of overexpressed pcDNA3.1+derived GABPA-Flag protein, plasmids were overexpressed in HEK cells via Lipofectamine 2000 (Invitrogen) according to the manufacturer’s specifications. After 24 h, cells were washed with ice-cold PBS and scraped with RIPA lysis buffer (1x TBS Nappi Naf, 1 % deoxycholate, 1 % Triton, 0.1 % SDS). Cells were transfered into centrifugation tubes, vortexed, and centrifuged for 10 min at 17,000 g. Supernatant was put into a new centrifugation tube and protein concentration was assessed with Bradford reagent (Roth) in a 96-well plate. 10% of cell extract was saved as input. Prior to immunoprecipitation, the nuclear extract of the samples was pre-cleared with 10 µl Protein G Dynabeads (Invitrogen). The samples were then incubated with the appropriate antibody (Anti-DYKDDDDK Epitope Tag antibody, Novus Biologicals, 1 µg) for 12 h at 4°C. The antigen-antibody complex was then incubated with 100 µl Protein G Dynabeads for 2 h, supernatant was saved as Post-IP fraction, and the beads were washed three times with RIPA buffer. Before protein elution, beads were washed two times with a low salt buffer (50 mM Tris-HCl, pH 7.4, 150 mM NaCl, 1 mM EDTA, 0.1 % NP-40), once with a high salt buffer (50 mM Tris-HCl, pH 7.4, 300 mM NaCl, 1mM EDTA, 0.1 % NP-40) and washed once more with the low salt buffer. Proteins were eluted by adding 50 µl of 100 mM Glycine-HCl (pH 2.5), vortexing for 5 seconds and incubating for 5 minutes. Centrifugation tubes were put onto a magnetic rack and supernatants were transfered into centrifugation tubes containing 5 µl of 1 M Tris-HCl (pH 8.3). Protein concentration was assessed by a Nanodrop photospectrometer (Thermo Scientific). Proteins were labelled with the Monolith Protein Labeling Kit RED-NHS 2nd Generation (NanoTemper) according to the manufacturer’s specifications. Degree of labeling was assessed. A serial dilution with the ligands of interest was prepared (1:1 dilution of buffer and ligand), followed by an incubation with a constant concentration of fluorescently labeled GABPA protein for 2-4 hours. The incubation mixes were loaded into Monolith NT115 Series capillaries and MST was performed on the Monolith NT.115 (MST power medium, excitation power 100%, 37°C). Technical replicates of n=6 were measured. Raw MST data were analyzed with the MO.Affinity Analysis 3 (x86) software provided by NanoTemper. Fit values of fraction bound was plotted against ligand concentration.

The following DNA sequences (IDT) were used for triplex target sites: *PRIM1_*TTS 5’-GTG GGT GGA TCA CCT GAG GTC AGG AGT TCA CGA CTA GCC TGG CCA ACA TG-3’ and *PIK3CG*-TTS 5’-ATC CAG CTG GAA GGA AGC CAA GAG GGT GCC CCA CCT CTC CA-3’. The following RNA sequences (IDT) were used for triplex forming oligonucleotides: *hnRNPU*_short TFR 5’-GAG GAU CAC UUG AGC UCA GGA GUU UGA GAC CAU CCU GGG C-3’ and *LAMC1-*TFR 5’-UGG UUU GGU UUG GUU UCC UUU UAA CUU UCU UUU UGU UAU UU-3’.

### Structural modeling

Protein-complex predictions were generated using AlphaFold3^43^ with full-length or domain-focused sequence combinations of GABPA, GABPB1 and DDX41. Model confidence was assessed using ipTM and pTM. The displayed models with the most consistent domain-resolved confidence and inter-chain agreement were selected for visualization. Scores for visualizing the tested combinations are reported in Supplementary Fig. 3.

### Conservation analysis

Orthologs for human GABPA, GABPB1 and DDX41 were identified using the targeted ortholog search tool fDOG^68^ in a collection of 18,412 species representing all three domains of life^69^. fDOG was run with default parameters using *Homo sapiens* as the reference taxon. Pair-wise protein feature architecture similarities between the detected orthologs and the human seed protein were scored with FAS^70^ using the routines implemented into fDOG. Orthology-based phylogenetic profiles were visualized and inspected using PhyloProfile v2.8^71^. These comparisons were not used as evidence that the proteins form a complex outside the experimentally studied human cells.

### Data availability

The proteomics and transcriptomics/genomics data supporting the findings of this study are available from the corresponding author upon reasonable request.

### Publicly available datasets used

CAGE-derived expression data from the FANTOM5 consortium^25^ were used to assess ETS transcription factor expression across 1,112 human primary cell and tissue samples. For the endothelial cell-specific analysis, samples annotated as aortic, arterial, lymphatic, microvascular, thoracic, umbilical vein or venous endothelial cells were selected. Expression values are shown as transcripts per million (TPM).

The following perturbation datasets were re-analyzed with OneStopRNAseq^72^: GSE118815, Endothelial-to-mesenchymal-transition (EndMT)^26^; GSE126426, axitinib or doxorubicin treatment^27^; GSE205913, palmitic acid (PA) treatment^28^; GSE70330, Hypoxia for 24h^29^; GSE145774, Hypoxia for 6h to 5d^30^; GSE276195, high, laminar, oscillatory or physiological shear stress^31^; GSE254958, IL-4, IFN-γ or TNFα (48h) treatment^32^; GSE225236, IL-6 treatment^33^; GSE230181, irradiation-induced senescence^34^; GSE236730, combined TGF-β1 and IL-1β treatment^35^; GSE207787, TNFα treatment for 16h^36^; GSE260954, FGF2 treatment^37^; GSE247027, estradiol treatment^38^; GSE227549, VEGF-A stimulation of endothelial spheroids^39^.

### Statistics

Unless otherwise indicated, data are presented as mean ± standard deviation (SD). Analyses were performed using Prism v10.5.0 or BiAS v10.12. The latter was also used to test for normal distribution and similarity of variance. In case of multiple testing, Tukey correction was applied. For multiple group comparisons ANOVA followed by post hoc testing was performed. Individual statistics of dependent samples were performed by paired t-test, of unpaired samples by unpaired t-test and if not normally distributed by Mann-Whitney test. P values of <0.05 was considered as significant. Unless otherwise indicated, n indicates the number of individual experiments.

## Acknowledgments

We thank Jana Wurzel for excellent technical assistance with the mass spectrometry. We are grateful to Katalin Pálfi for the help with cell culture and Leo Kurian for insightful discussions on the manuscript.

This work was supported by the Goethe University Frankfurt am Main, the Deutsche Forschungsgemeinschaft (DFG, German Research Foundation) under Germany´s Excellence Strategy – EXC 2026, Cardio-Pulmonary Institute, Project ID: 390649896, the DFG Transregio TRR267 (Project-ID 403584255 - TRR 267; TP A04 (to M.S.L.), TP A06 (to R.P.B.), and TP Z02 (to I.W.)) and by the Hessian research funding program LOEWE/2/18/519/03/11.001(0005)/124 Lipid Space.

## Author information

### Author contributions

P.T., M.E.B, R.P.B. and M.S.L. designed the experiments. P.T., A.Y.K., M.E.B., S.G., A.C.-O., I.W. and M.S.L. performed the experiments. P.T., T.W., M.E.B., S.G., A.C.-O., I.W. and M.S.L. analyzed the data. T.W., S.Z., S.G., I.E. and M.S.L. performed bioinformatics. J.A.O., R.S., S.K. helped with research design and advice. R.P.B and M.S.L. wrote the manuscript. All authors interpreted the data and approved the manuscript.

