## Supplementary Figures for "GABPA and DDX41 link angiogenic function to RNA-DNA triplex interactions"

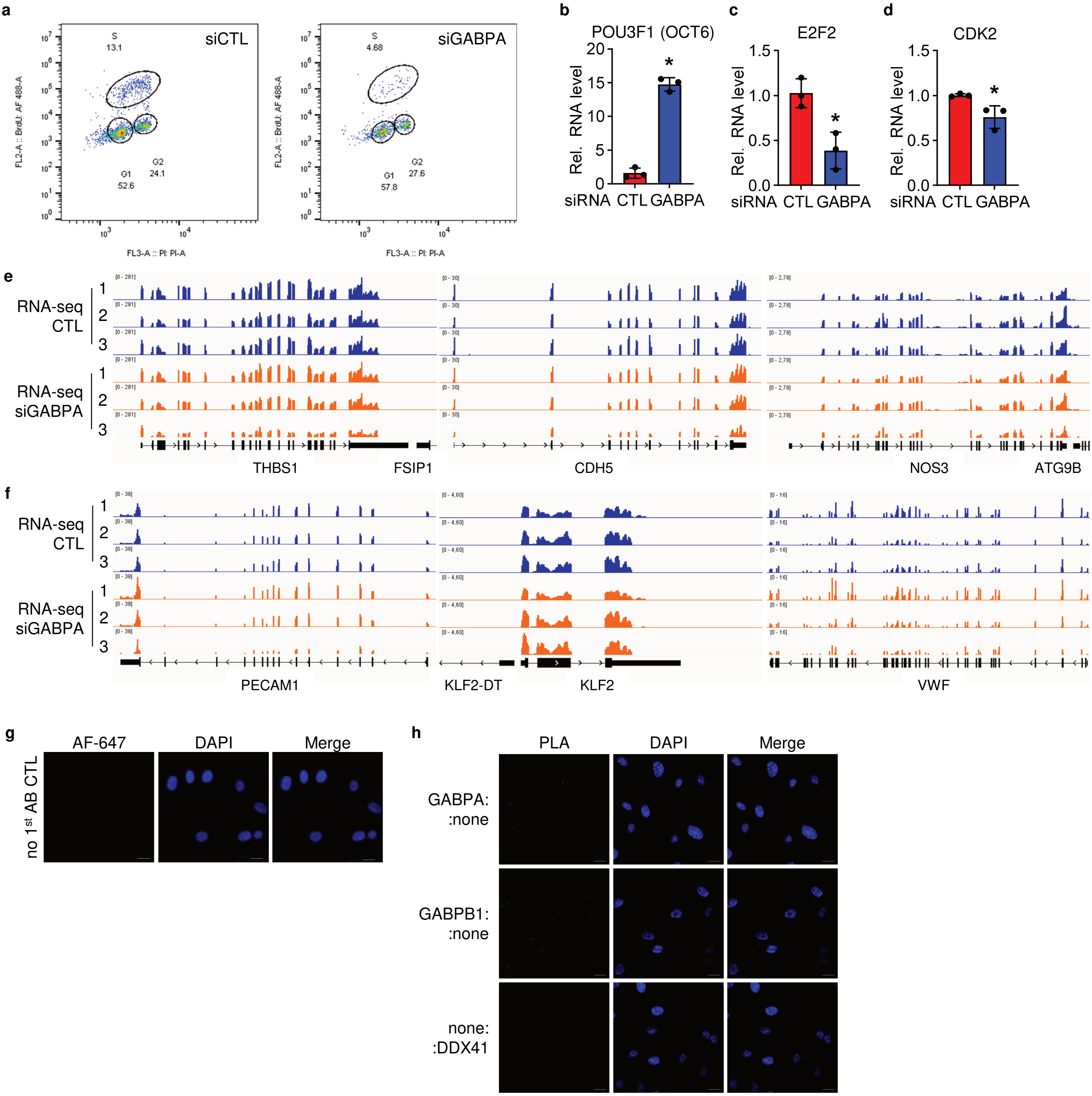



**Supplementary figure 1.**
**(a)** Supplemental cell-cycle analysis corresponding to Fig. 1m. **(b-d)** RT-qPCR for *POU3F1* (OCT6) (b), *E2F2* (c) or *CDK2* (d) after knockdown of GABPA in HUVEC. n=3, unpaired t-test. **(e)** Integrative Genome browser (IGV) tracks of the siGABPA RNA-seq data at selected key endothelialc gene loci (left: chr15:39,579,079-39,601,466 (hg38), middle: chr16:66,364,691-66,406,784 (hg38), right: chr7:150,989,017-151,016,588 (hg38). **(f)** Integrative Genome browser (IGV) tracks of the siGABPA RNA-seq data at selected key endothelial gene loci (left: chr17:64,317,415-64,392,860 (hg38), middle: chr19:16,322,826-16,330,685 (hg38), right: chr12:5,946,877-6,126,670 (hg38). **(g)** Immunofluorescence of HUVEC with no-primary-antibody control. AF-647-labelled secondary antibodies indicate protein localization and DAPI stains nuclei. Scale bar indicates 10 µm. **(h)** PLA control experiments corresponding to Fig. 3d. DAPI stains nuclei and PLA dots indicate proximity-based signal. Scale bar indicates 10 µm. CTL, scrambled siRNA. Error bars are defined as mean +/- SD. $*p<0.05$.

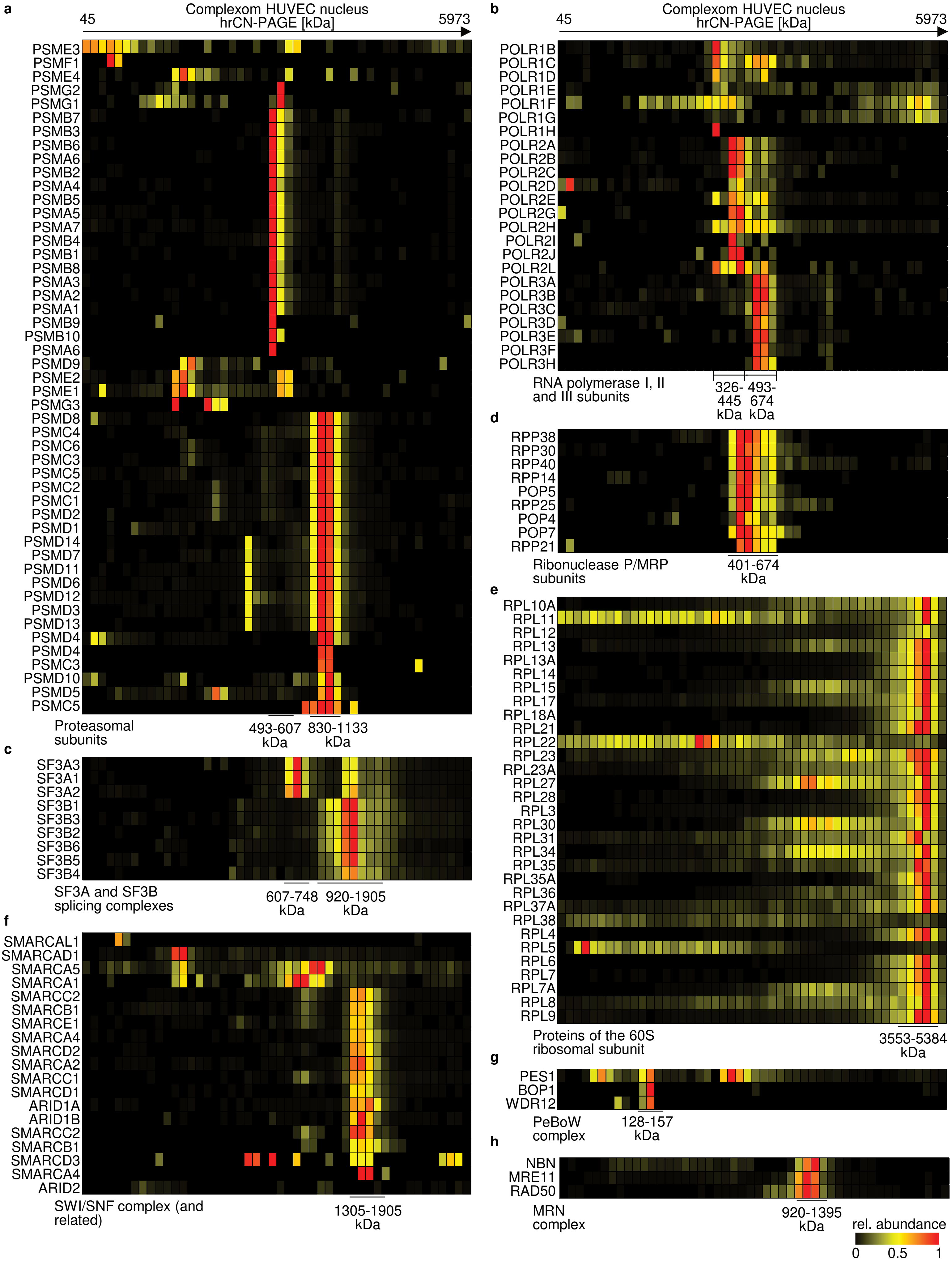


**Supplementary figure 2.**
**(a-h)** Complexome analysis of the indicated nuclear protein assemblies in HUVEC nuclei, including proteasomal subunits, RNA polymerase subunits, SF3A/SF3B splicing complexes, ribonuclease P/MRP subunits, SWI/SNF and related chromatin-remodelling complexes, 60S ribosomal subunits, PeBoW complex components and the MRN complex.

**a**

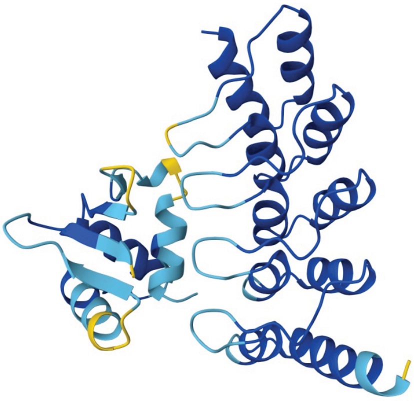

GABPA ETS domain
GABPB1 5xANK domain
ipTM = 0.32
pTM = 0.73

**b**

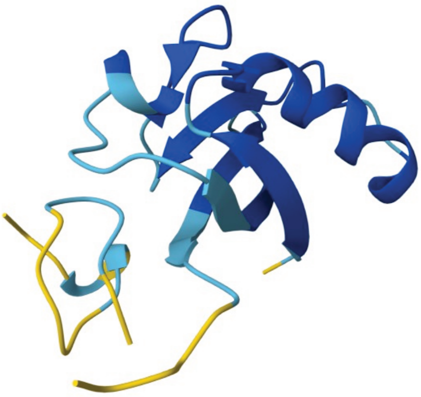

GABPA On-SighT (OST) domain
DDX41 CCHC ZNF domain
ipTM = 0.6
pTM = 0.78

**c**

| Domain/Protein 1 | Domain/Protein 2 | Domain/Protein 3 | ipTM | pTM |
|---|---|---|---|---|
| GABPA full | ANK GABPB1 | CCHC DDX41 | 0.89 | 0.51 |
| ANK GABPB1 | OST GABPA | - | 0.78 | 0.87 |
| OST GABPA | CCHC DDX41 | - | 0.6 | 0.78 |
| ANK GABPB1 | IDR GABPA | - | 0.48 | 0.85 |
| GABPA full | GABPB1 full | - | 0.47 | 0.4 |
| IDR GABPA | helicase C-terminal domain DDX41 | - | 0.45 | 0.85 |
| DDX41 101-211 | HCFC1 GABPB1 | - | 0.45 | 0.52 |
| ANK GABPB1 | helicase C-terminal domain DDX41 | - | 0.44 | 0.7 |
| DDX41 Cterm 567-622 | PNT GABPA | - | 0.44 | 0.67 |
| ETS GABPA | CCHC DDX41 | - | 0.43 | 0.8 |
| DDX41 101-211 | PNT GABPA | - | 0.42 | 0.66 |
| DDX41 Nterm 1-100 | ETS GABPA | - | 0.37 | 0.49 |
| OST GABPA | HCFC1 GABPB1 | - | 0.37 | 0.58 |
| DDX41 Nterm 1-100 | ANK GABPB1 | - | 0.36 | 0.65 |
| IDR GABPA | helicase domain DDX41 | - | 0.34 | 0.81 |
| DDX41 Cterm 567-622 | HCFC1 GABPB1 | - | 0.34 | 0.44 |
| PNT GABPA | HCFC1 GABPB1 | - | 0.33 | 0.64 |
| ANK GABPB1 | ETS GABPA | - | 0.32 | 0.73 |
| PNT GABPA | CCHC DDX41 | - | 0.32 | 0.79 |
| ANK GABPB1 | helicase domain DDX41 | - | 0.31 | 0.6 |
| HCFC1 GABPB1 | helicase C-terminal domain DDX41 | - | 0.3 | 0.71 |
| ETS GABPA | HCFC1 GABPB1 | - | 0.28 | 0.56 |
| triple GABPA GABPB1 DDX41 all full | | - | 0.28 | 0.34 |
| DDX41 Nterm 1-100 | PNT GABPA | - | 0.26 | 0.47 |
| ANK GABPB1 | PNT GABPA | - | 0.25 | 0.7 |
| DDX41 Cterm 567-622 | ANK GABPB1 | - | 0.25 | 0.73 |
| DDX41 101-211 | ANK GABPB1 | - | 0.25 | 0.75 |
| DDX41 Nterm 1-100 | OST GABPA | - | 0.24 | 0.45 |
| PNT GABPA | helicase C-terminal domain DDX41 | - | 0.22 | 0.68 |
| DDX41 Cterm 567-622 | IDR GABPA | - | 0.21 | 0.45 |
| DDX41 101-211 | ETS GABPA | - | 0.21 | 0.58 |
| DDX41 Nterm 1-100 | HCFC1 GABPB1 | - | 0.2 | 0.3 |
| GABPB1 full | DDX41 full | - | 0.2 | 0.39 |
| DDX41 Cterm 567-622 | ETS GABPA | - | 0.2 | 0.58 |
| GABPA full | DDX41 full | - | 0.19 | 0.39 |
| OST GABPA | helicase C-terminal domain DDX41 | - | 0.15 | 0.63 |
| DDX41 101-211 | IDR GABPA | - | 0.15 | 0.38 |
| DDX41 Cterm 567-622 | OST GABPA | - | 0.14 | 0.52 |
| HCFC1 GABPB1 | helicase domain DDX41 | - | 0.13 | 0.43 |
| OST GABPA | helicase domain DDX41 | - | 0.12 | 0.39 |
| DDX41 101-211 | OST GABPA | - | 0.12 | 0.54 |
| PNT GABPA | helicase domain DDX41 | - | 0.11 | 0.63 |
| ETS GABPA | helicase C-terminal domain DDX41 | - | 0.1 | 0.65 |
| DDX41 Nterm 1-100 | IDR GABPA | - | 0.08 | 0.26 |
| ETS GABPA | helicase domain DDX41 | - | 0.08 | 0.57 |

**Supplementary figure 3.**
**(a-c)** AlphaFold3 results of the interaction between the ETS domain of GABPA and the ankyrin repeats of GABPB1 (a), the GABPA OST domain and the DDX41 CCHC-type zinc finger domain (b) or across full length and different individual GABPA, GABPB1 and DDX41 proteins/domains (c) ipTM (interaction score), interface predicted TM-score; pTM, predicted TM-score (template modeling score).

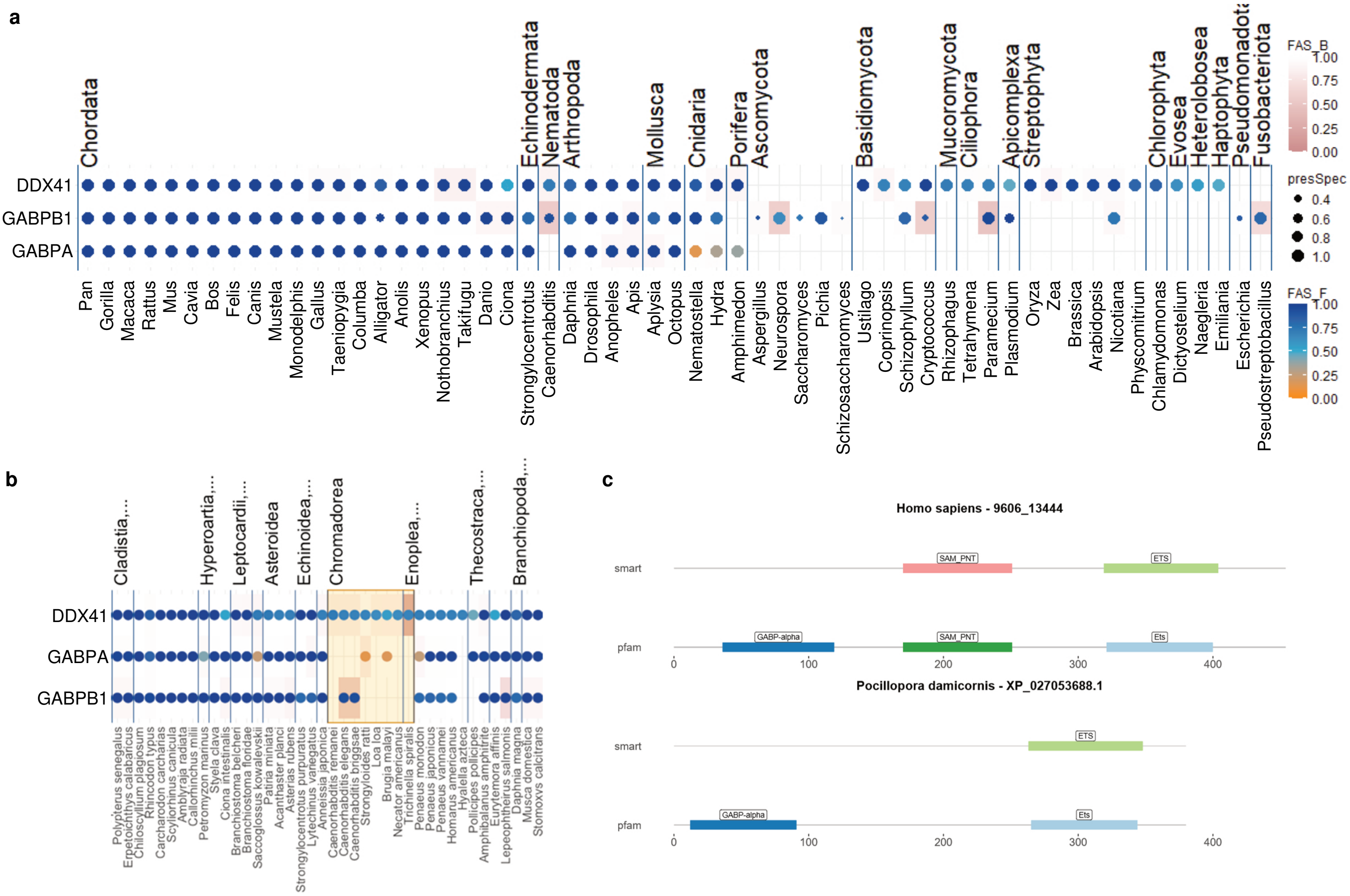


**Supplementary figure 4.**
**(a, b)** Phylogenetic profiles of GABPA, GABPB1 and DDX41 across selected taxonomic groups. Taxonomic groups along the x-axis. Dot size indicates the percentage of species within each supertaxon possessing an ortholog (presSpec). Dot color and cell background shading represent forward (FAS_F) and backward (FAS_B) feature architecture similarity (FAS) scores, respectively, measuring domain architecture conservation relative to the *Homo sapiens* reference proteins. **(c)** Domain structure of GABPA from the Pfam and SMART protein domain databases showing the presence of domains in *Homo sapiens* versus *Pocillopora damicornis*, also known as cauliflower coral belonging to the phylum Cnidaria. Numbers indicate amino acids of GABPA.

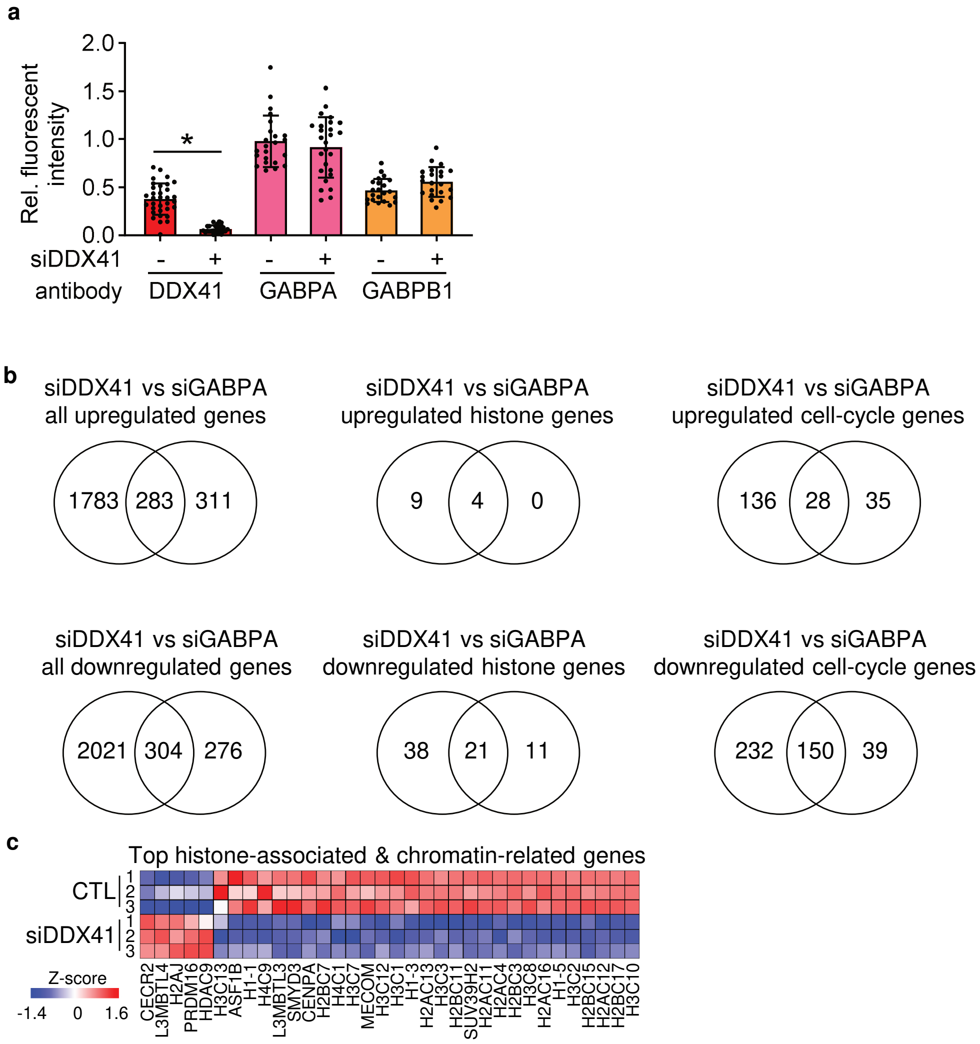


**d**

| Terms | Database | ID | CTL vs. siDDX41 Input No. | CTL vs. siDDX41 Background No. | p-adjusted value |
| --- | --- | --- | --- | --- | --- |
| Angiogenesis | PANTHER | P00005 | 55 | 161 | 0.00002 |
| EGF receptor signaling pathway | PANTHER | P00018 | 39 | 114 | 0.00055 |
| p53 pathway | PANTHER | P00059 | 30 | 81 | 0.00119 |
| CCKR signaling map | PANTHER | P06959 | 51 | 176 | 0.00136 |
| Apoptosis signaling pathway | PANTHER | P00006 | 34 | 108 | 0.00434 |
| Integrin signalling pathway | PANTHER | P00034 | 46 | 166 | 0.00520 |
| Endothelin signaling pathway | PANTHER | P00019 | 27 | 79 | 0.00563 |
| TGF-beta signaling pathway | PANTHER | P00052 | 29 | 91 | 0.00852 |
| DNA replication | PANTHER | P00017 | 11 | 19 | 0.00986 |
| Oxidative stress response | PANTHER | P00046 | 18 | 45 | 0.00995 |
| De novo pyrimidine deoxyribonucleotide biosynthesis | PANTHER | P02739 | 9 | 14 | 0.01510 |
| B cell activation | PANTHER | P00010 | 21 | 61 | 0.01678 |
| PDGF signaling pathway | PANTHER | P00047 | 35 | 127 | 0.01933 |
| Wnt signaling pathway | PANTHER | P00057 | 67 | 295 | 0.02437 |
| VEGF signaling pathway | PANTHER | P00056 | 21 | 65 | 0.02770 |
| Interleukin signaling pathway | PANTHER | P00036 | 26 | 88 | 0.02788 |
| p38 MAPK pathway | PANTHER | P05918 | 14 | 37 | 0.03714 |

**Supplementary figure 5.**
**(a)** Quantification of nuclear immunofluorescence (IF) signal for DDX41, GABPB1, and GABPA normalized to DAPI intensity from Fig. 4i-k. n=22-33, One-Way ANOVA with Tukey post hoc test. **(b)** Venn diagrams showing the overlap of total, histone-related, and cell cycle-associated up and downregulated DEGs from RNA-seq following DDX41 or GABPA KD. **(c)** Top differentially expressed histone-associated and chromatin-related genes identified by RNA-seq after DDX41 KD. **(d)** PANTHER pathway enrichment analysis of DEGs from DDX41-KD RNA-seq. CTL, scrambled siRNA. Error bars are defined as mean +/- SD. *$p<0.05$.

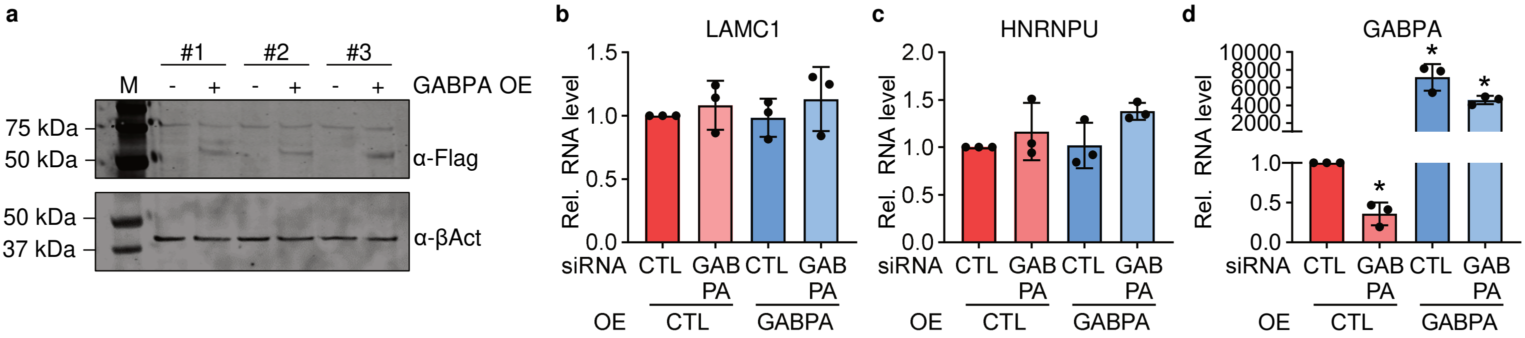


**Supplementary figure 6.**
**(a)** Western analysis after pCMV6-GABPA-Myc-DDK overexpression in three independent HUVEC batches (marked as #). Anti-Flag was used to detect GABPA, and anti-beta-actin served as loading control**. (b-d)** RT-qPCR of TFRs (*LAMC1*, *HNRNPU*) and *GABPA* after siRNA-mediated knockdown of GABPA, followed by rescuing GABPA by overexpression in HUVECs. n=3, One-way ANOVA wit Tukey post hoc test. CTL, scrambled siRNA. Error bars are defined as mean +/- SD. *$p<0.05$.
